# DNA-encoded non-covalent multivalent architectures enables investigation of multivalent protein-glycan recognition *in vivo*

**DOI:** 10.64898/2026.12.14.774015

**Authors:** Guilherme M. Lima, Claire Yi-Ling Yang, Zeinab Jame-Chenarboo, Shreyas Gupta, Xianyang Wang, Xingyang Qiu, Tareq Ahmed, Joann Chongsaritsinsuk, Christoph Rademacher, Stacy A. Malaker, Lisa Willis, Lai-Xi Wang, Matthew S. Macauley, Ratmir Derda

**Affiliations:** Department of Chemistry, University of Alberta; Edmonton, AB T6G 2G2, Canada; Department of Chemistry and Biochemistry, University of Maryland; College Park, MD, 20742, USA; Department of Chemistry, Yale University; New Haven, CT 06511, USA; Department of Pharmaceutical Sciences, University of Vienna, Vienna, Austria; Department of Microbiology, Immunology and Genetics, University of Vienna, Austria; Department of Biological Sciences, University of Alberta; Edmonton, AB T6G 2M9, Canada; Department of Medical Microbiology and Immunology, University of Alberta; Edmonton, AB T6G 2J7, Canada

## Abstract

Multivalent non-covalent interactions are foundations of many platforms in diagnostics, biotechnology, and life sciences. However, assembly of non-covalent architectures from multivalent components leads to aggregation colloquially known as a Hook Effect. We describe DNA-encoded technology for non-covalent display of arbitrary molecular components on prospectively barcoded nanostructures. DNA makes it possible to detect aggregation events on an attomolar scale and identify regimes that range from rapid aggregation, metastable regimes maturing to aggregates, or transiently stable regions that avoid aggregation. Understanding the phase diagram made it possible to assemble a DNA-encoded "liquid non-covalently displayed array (LiNDA)" in which glycans, proteins, and in principle any molecules with a biotin-tag are displayed non-covalently on DNA-barcoded virions. We demonstrate that LiNDA robustly detects biological interactions that target phage to the surface of cells and in animals. The technology described in this report is broadly applicable to manufacturing, detection of aggregation, and downstream biological evaluation for many nanostructures that contain DNA, making it possible to develop precision targeting of such structures *in vivo*.

## Main Text

Assembly of nano- and micro-scale structures via non-covalent interactions has been employed in manufacturing and diagnosis for nearly a century. A fundamental hallmark of these assemblies is balance between homogeneous non-covalent assemblies and aggregation. The Karl Landsteiner blood test and commodity lateral flow assays are examples of beneficial use of non-covalent aggregates ^1, 2^. Enzyme-linked assays (ELISA) employ identical non-covalent assemblies but by design they avoid aggregation owing to the continuous, rigid nature of 2D surfaces on which they are conducted. Liposomes and lipid nanoparticles are non-covalent assemblies prepared in bulk solutions to encapsulate DNA, RNA, modified oligonucleotides as antisense oligonucleotide (ASO) therapeutics to deliver genetic medicines, therapeutics, and vaccines. Such nanoparticles have been extensively characterized to yield the phase diagrams that delineate aggregation from productive assembly regimes ^3^. Various forms of spectroscopy and microscopy characterize balance between aggregation and productive assembly in non-covalent assemblies, and these methods require a macroscopic amount of material. Here, we describe the characterization of non-covalent assemblies that encapsulate DNA, but we repurpose this DNA to report the aggregation status of the final product in 1-10 copies of such aggregates. As these structures encapsulate DNA, the DNA sequence also encodes the chemical composition and density of the molecules displayed on their surface.

DNA-encoded multivalent display of molecules on the surface of phage gave rise to phage display, a technology that has enabled the discovery of multiple drugs ^4^. The relation between phenotype on the outside of the virion and genotype inside the virion has been extended to produce a multivalent display of many other classes of molecules on the surface of filamentous phage ^5–8^. Prospective DNA barcoding makes it possible to build 1:1 correspondence between DNA sequence in phage genome and the density and composition of any molecule covalently ligated to the surface of the phage. An even broader extension of such multivalent display would be manufacturing of prospectively-barcoded multivalent assemblies built via non-covalent interactions. Here, we employ a classical strong non-covalent interaction between biotin and streptavidin to explore the fundamental regime in assembly of such structures. We confirm that assembly of non-covalent architectures from multivalent compounds follows a classical Hook Effect and we employ phage DNA at the heart of these non-covalent assemblies to detect aggregation events on an attomolar scale (100-1000 molecules total) and identify regimes that range from rapid aggregation, metastable regimes maturing to aggregates, or transiently-stable regions that avoid aggregation. Results make it possible to create non-covalent DNA-barcoded multivalent assemblies that are compatible with *in vivo* experiments in animals and that can, in principle, be further translated to development of DNA-encapsulating nanostructures for targeted delivery of genetic medicines.

## Results and Discussion

### Attomolar quantification of aggregate regimens

We envisioned that non-covalent display of any water-stable molecule bearing a biotin tag can be accomplished by building a multivalent display of streptavidin (SA). However, analysis of the Hook effect diagram anticipates that aggregation in this non-covalent assembly is unavoidable due to the multivalent nature of the display. To characterize this process, we employed biotinylated M13 phage virions with built-in DNA barcodes for prototypical DNA-barcoded nanostructures (Fig. 1A). Reaction of M13 phage with biotin-PEG_4_-NHS ester installed a defined number of biotin molecules on pVIII protein (Fig. S1A), which were further incubated with 1 to 100 equivalents of SA to yield φ-SA nanostructures (Fig. 1B-D). In five distinct phage preparations, MALDI detected 300 copies of p8-biotin and fluorescence/qPCR measurement yielded 300 SA per phage for the same *N* = 5 replicates (Fig. S1B-E). This observation suggested that SA reproducibly caps all available biotins displayed on phage in a ratio of 1 SA per 1 biotin. We show that aggregation of DNA-barcoded nanostructures can be quantified with attomolar sensitivity by taking a first derivative of the qPCR outcomes (dCq/dC, or dCq/dN, or Cq’) from serial dilution (Fig. 1E-G). A homogeneous solution yields a smooth Cq’ curve with no extrema differential (Fig. 1E), whereas aggregated samples yielded an abrupt jump in Cq and distinct peak Cq’ curves (Fig. 1F). Figure 1G describes aggregation-free non-covalent assembly produced by adding 100x excess of SA. In contrast, aggregates of 100-1000 participles in size are formed by mixing an equimolar ratio of biotinylated nanostructure and SA (Fig. 1F). The *N* at the extremum of Cq’ curve is the number of molecules in an aggregate (Fig.1E-G). The resolution of this analysis is tuned by dilution ratio (fig. S2). Due to amplification of single molecules of DNA, qPCR identifies individual aggregates with 1000 molecules (i.e., 0.0166 attomoles in PCR reaction) exceeding the sensitivity of spectroscopic techniques like dynamic light scattering (DLS) and microscopy-based detection of aggregation by many orders of magnitude. Exploration of the aggregation outcome as a function of the concentration of components rapidly builds a phase diagram of the aggregation (fig. S3). Any other chemically and enzymatically biotinylated viral particle, virus-like particle, or even artificial liposome or lipid nanoparticle (LNP) that contains a DNA barcode inside and biotin on the outside can be subject to the same steps described below. Most importantly, all such structures would exist in similar complex phase diagrams of aggregation regimes.

**Fig. 1.**
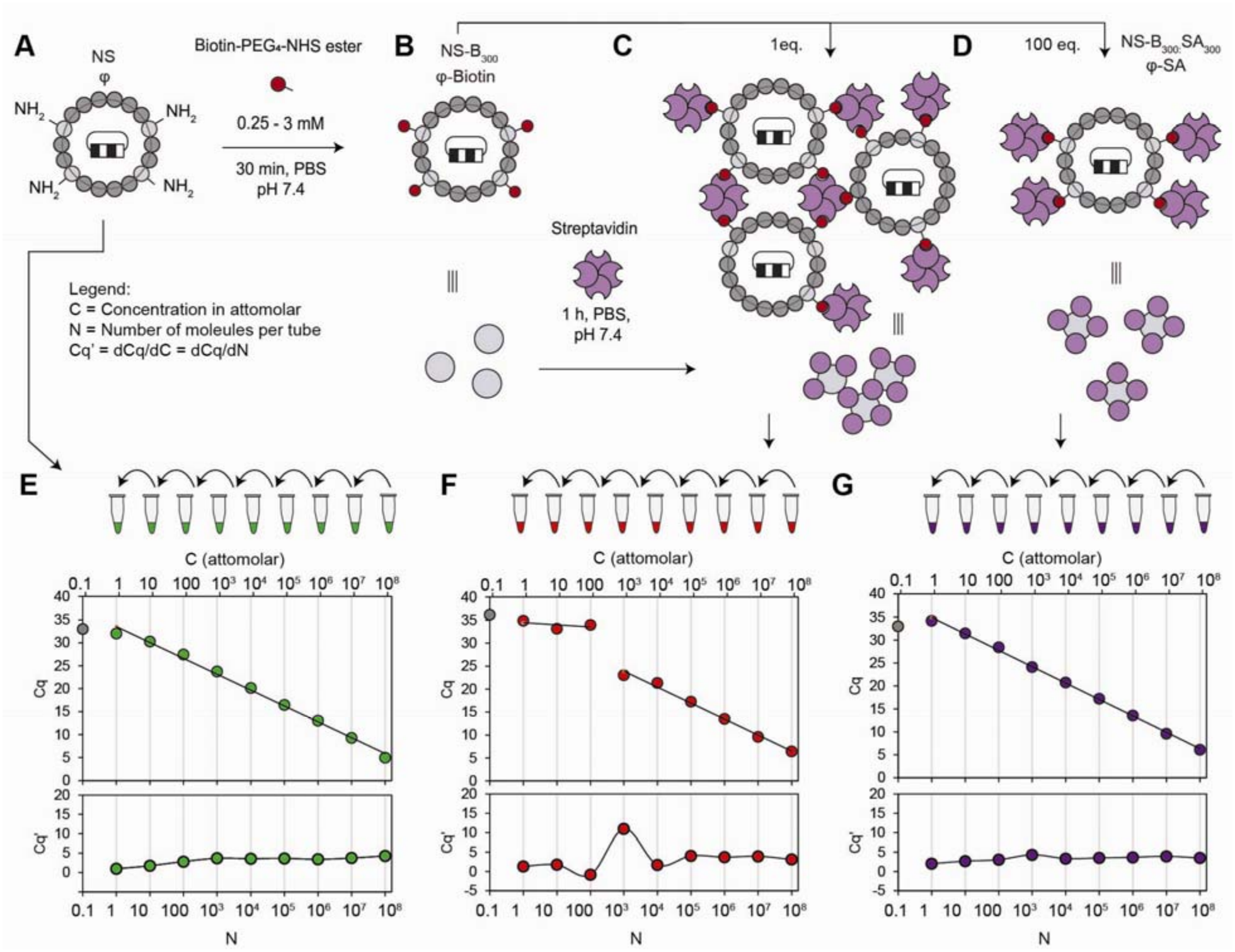
Characterization of phage aggregate regimens by qPCR. (**A**) Scheme of φ-SA synthesis via chemical biotinylation of phage. (**B**) A serial dilution series followed by measurement by qPCR for quantifying phage aggregates at different concentrations of streptavidin. Individual phage particles can be diluted to 1-10 phage particles as opposed to non-aggregate phage solution. Grey dot indicates Cq value for blank solution (no phage added). NS = nanostructure

PCR analysis highlighted a metastability of the non-covalent assemblies. Purification of phage by centrifugation has been employed since the 1900s ^9^ but this method yielded aggregates within minutes as centrifugal forces compact phage particles (fig. S4). Dialysis transiently produced metastable multivalent displays that formed aggregates over the course of 2-3 days (fig. S5). The kinetics of aggregation is consistent with the off-rate of biotin:streptavidin interactions (1-2 days). It is likely to occur faster for other non-covalent displays. Desthiobiotin, a weak SA binder delayed aggregation while also delaying formation of non-covalent aggregates (fig. S6). The combined observation reinforces the thermodynamic drive of multivalent display based on non-covalent interactions towards minimums. Aggregation can be delayed but it cannot be avoided. Homogeneous aggregate-free assembly can be manufactured transiently over time. They aggregate by converting "in cis" non-covalent interactions that hold the assembly together to "in trans" interactions that form an aggregate. In contrast, manufacturing and storage in a region of phase diagram that thermodynamically disfavors aggregation (in the presence of super stoichiometric amounts of streptavidin) can maintain these non-covalent assemblies free of aggregates.

### Liquid non-covalently displayed array (LiNDA) supports quantitative profiling of glycan-binding proteins in vitro and in vivo

Given a transient nature of aggregation-free non-covalent assemblies, we devised a rapid parallel preparation of non-covalent display of molecules on DNA-barcoded nanoscale assemblies by serial dilution. Starting from biotinylated phage with built-in DNA barcode, addition of 100-fold molar excess of or neutravidin (NA) forms homogeneous aggregate-free structures in <10 minutes. Dilution maintains these structures in the aggregation-free part of the phase diagram. After 100x dilution, addition of super-stoichiometric amount of biotinylated molecule M completes the second step yielding a DNA-barcoded multivalent display of M on the surface of bacteriophage (Fig. 2A-C). As first example, we produced a liquid non-covalently displayed array (LiNDA) of biotinylated glycan-binding proteins (GBPs). We first characterized each biotinylated lectin using Liquid Glycan Array (LiGA) (fig. S7-S9). We then used flow cytometry to measure binding of individual lectins wild-type (WT) U937 cells, genetic knockout of CMP-Sialic acid Synthetase (CMAS^KO^), carbohydrate sulfotransferase 1 overexpressing (CHST1^O/E^), and genetic knockout of α2-3-sialyltransferase 1 (ST3Gal1^KO^) cells (Fig 2D, fig. S10). We then produced LiNDA from these lectins and performed binding of LiNDA to WT U937, CMAS^KO^, CHST1^O/E^ and ST3Gal1^KO^ cells. Next-generation sequencing (NGS) analysis yielded observations parallel between LiNDA and binding of individual lectins measured by flow cytometry (Fig. 2D-E). The only notable discrepancies were observed for the *Ulex europaeus* agglutinin lectin (UEA), the catalytically inactive poly-sialic acid–binding lectin EndoN_DM,_^10^ and the proteolytically inactive E447D mutant of mucinase StcE.^11^ The discrepancies were likely caused by avidity effects arising from multivalent display of lectins on phage rather than from inter-lectin interactions, as binding of individual clonal phages to cells closely recapitulated results observed by NGS (Fig. S11). Aside from this exception, the remaining binding profiles were highly consistent across methods and validates the LiNDA concept. We also measured LiNDA alongside lectins covalently display liquid lectin array (LiLA)^8^ containing diCBM40 (φ-Sc-CBM), MBP (φ-Sc-MBP), Siglec-7 (φ-Sc-Sig7), and inactive R124A Siglec7 mutant (φ-Sc-Sig7R) proteins.^12^

**Fig. 2.**
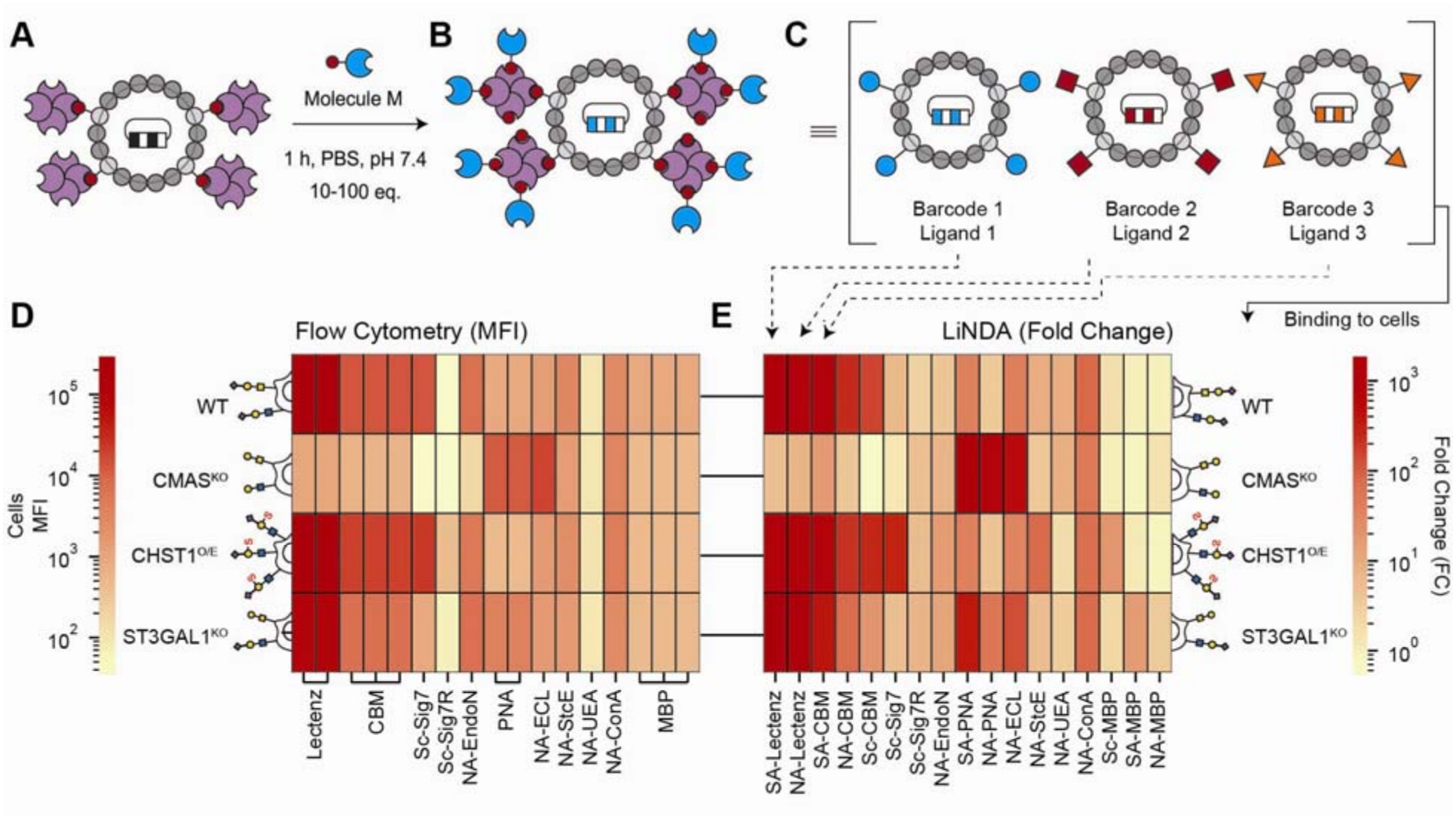
Assembly of DNA-barcoded nanostructures enables profiling of glycan-binding proteins *in vitro*. (**A**) Scheme of φ-M synthesis which starts with display of neutravidin on a biotinylated nanostructure. (**B**) Molecule M binds non-covalently to φ-NA phages. (**C**) Liquid non-covalent library of M molecules. (**D**) Heatmap showing binding of individual components of LiNDA to WT, CMAS^KO^, CHST1^O/E^ and ST3Gal1^KO^ U937 cells as measured by standard flow cytometry. (**E**) Heatmap showing binding profile of LiNDA against the same set of cells using NGS.

DNA-barcoded libraries of proteins have been used in >1000 publications since 2017 ^13^ and CITE-Seq or similar formats report composition of molecules on cell surface via DNA-barcode attached to the protein. A multivalent display of proteins on phage virions is conceptually equivalent to CiTE-Seq; however, the protected DNA in phage makes it possible to employ such display *in vivo*, within live animals and even humans^14, 15^. We build on this capacity to test whether non-covalent arrays (LiNDA) of GBPs exhibit different performance *in vivo* and *in vitro*. We profiled a library of covalently and non-covalently displayed lectins on homogenized organs and cells *in vitro* (Fig. 3A) and then we injected the same LiNDA into mice and analyzed homing of the same lectins to the same organs *in vivo*. We observed that covalently displayed and non-covalently displayed proteins exhibited distinct *in vivo* performances (Fig. 3B-C) upon injection of the same library in mice (Fig. 3D).

**Fig 3.**
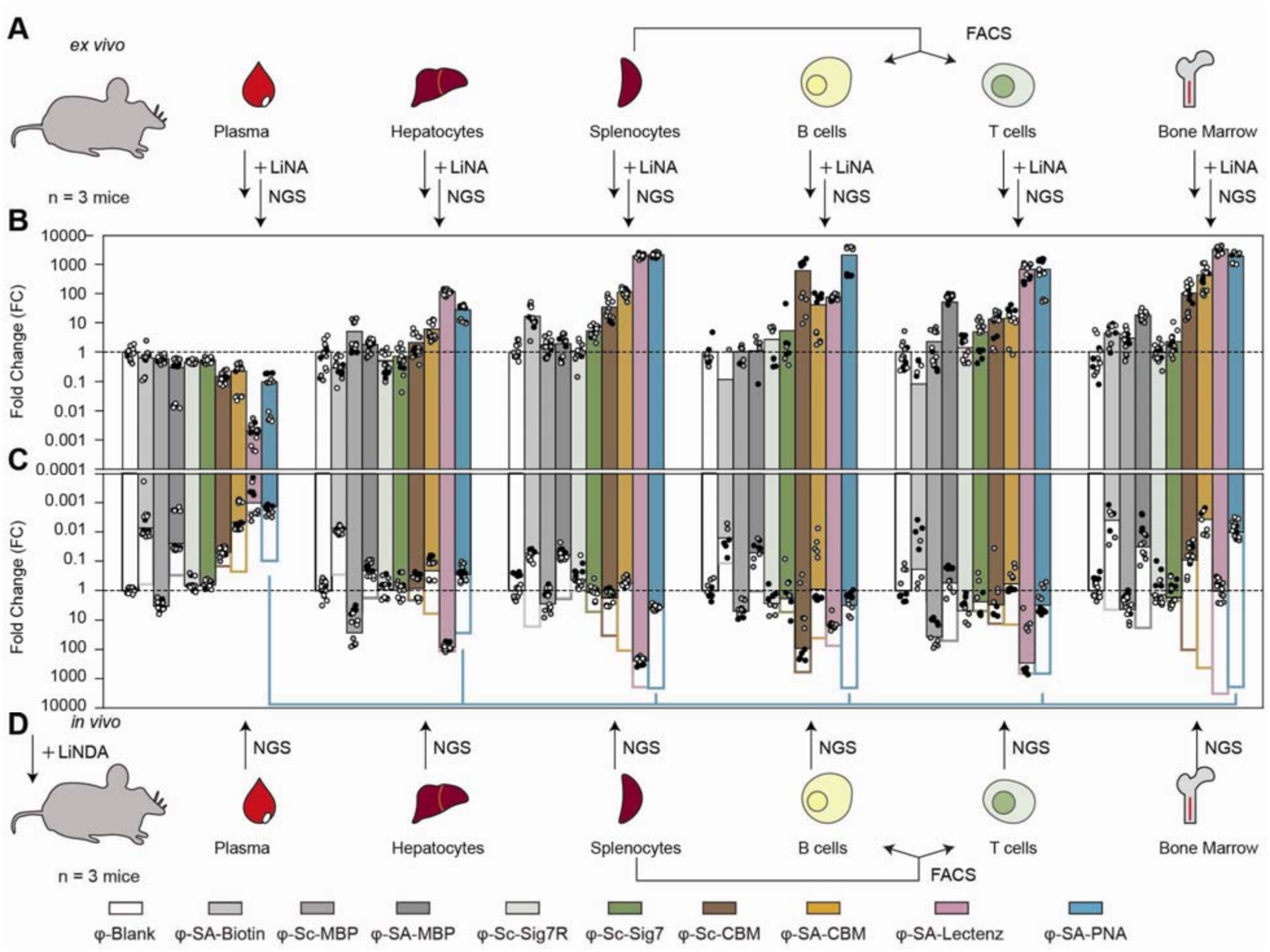
*Ex vivo* and *in vivo* profiling using LiNDA. (**A**) Scheme of *ex vivo* glycan profiling (*n = 3* animals for each experiment). For *ex vivo* profiling, LiNDA is incubated with cells after organ homogenization, red blood cell (RBC) lysis and FACS. (**B**) *Ex vivo* binding profile of LiNDA on plasma, splenocytes, hepatocytes, bone marrow cells, B-cells and T-cells. **(C)** *In vivo* binding profile of LiNDA on plasma, splenocytes, hepatocytes, bone marrow cells, B-cells and T-cells. (**D**) Scheme of *in vivo* glycan profiling (*n = 3* animals for each experiment). For *in vivo* profiling LiNDA is injected in the mouse tail vein prior to processing. In **B** and **C**, FC of φ-blank clones was set to one. For *ex vivo* profiling of B-cells and *in vivo* profiling of T and B-cells, *n* = 2 mice. Samples with insufficient number of total SDB reads (<100 reads) were excluded from the analysis. Bar height represents the mean and FC values less than 0.0001 are not shown. Values represent mean of *n* = 2-3 (technical replicates) x 5 (DNA barcodes per construct).

Discovery of ligands that induce effective homing to specific cells *in vivo* is an active area of research and extrahepatic delivery of nanostructures that deliver DNA, ASO, and other genetic medicines is yet an unsolved challenge ^16, 17^. Our observations show that caution is needed when extrapolating cell binding of multivalent constructs *in vitro* to observations *in vivo.* The *in vitro* binding does not guarantee recapitulation *in vivo*. An anticipated difference between *in vitro* and *in vivo* was for bone marrow cells that cannot be easily reached from the circulation. Cells of the bone marrow are also more likely to change their phenotype upon isolation when compared to hepatocytes and splenocytes. An anticipated observation was diametrically opposed performance of nanostructures decorated by peanut agglutinin (PNA) lectin which bound to many cells *in vitro* but failed to home to the same type of cell when PNA-decorated the same nanostructures were injected into live mice (Fig. 3B-C). Similarly, the difference between Sig7 and Sig7R binding to splenocytes *in vitro* was significantly attenuated in spleen-homing experiment *in vivo*.

We repeated the *in vivo* experiment with an expanded library containing all lectins from the initial *in vitro* experiment (fig. S12). The expanded library recapitulated the initial observations: Lectenz remained the strongest binder across all cells, whereas PNA showed low binding. In addition, all lectins were marked depleted in plasma, and a moderate reduction in the liver was observed. However, the differences in binding between T and B cells observed in the initial experiment became less pronounced with the extended panel of lectins. We also observed a marked increase in the binding of control phages displaying MBP and biotin (fig. S12).

### Non-covalent display of glycans on LiNDA

As an orthogonal example of biotinylated molecules displayed on LiNDA, we employed the digalactosylated biantennary complex-type *N*-glycan (G2) and an array of high-mannose type N-glycans, including the natural Man9GlcNAc2 glycan (Man9) and its fluorinated derivatives (2F-Man9, with 2-deoxy-2-fluoro modification of the mannose moieties; 6F-Man9, with 6-deoxy-6-fluoro modification of the mannose moieties; and 2,6F-Man9, with 2,6-dideoxy-2-6difluoro modification of the mannose moieties (fig. S13). The N-glycans were functionalized with a biotin tag at the reducing end. We included the fluorinated structures to whether the technology can interrogate not only naturally occurring glycans, but also chemically modified structures. During preparation of this DNA-encoded liquid non-covalent displayed array that displays *N*-glycans, we detected no evidence for aggregation (fig. S14). Non-covalent LiNDA display of glycans were combined with previously reported Liquid Glycan Array (LiGA) display containing a covalent display of G2 and Man9.

NGS uncovered binding preference of chemically modified 2F-Man9 for ConA, preferential binding of natural Man9 to WT DC-SIGN, and binding of both Man9 and 2F-Man9 to DC-SIGN mutants M270F and T314A (Fig. 4A). Man9 azido consistently exhibited reduced binding across all proteins (Fig. 4A). There were no differences in binding behavior of G2 glycan displayed at similar densities on covalent LiGA vs. non-covalent LiNDA (Figure 4A). M270F and T314A are point mutations that mimics the occupied and unoccupied states of a cryptic allosteric pocket, respectively. M270F has higher affinity, whereas T314 has lower affinity compared to WT DC-SIGN. ^18^ The preferential binding of 2F-Man9 by ConA may be related to the environment surrounding the C2 position of mannose. Structural analysis of ConA-mannoside complex revealed that O3, O4, O5, and O6 participate in hydrogen bonding with the protein, whereas O2 engages in a water-mediated interaction ^19^. This suggests that the C2 position is more permissive to modification. Furthermore, the presence of a hydrophobic region near the binding pocket may provide a favorable environment for the fluorine substituent ^20^. In contrast, fluorination at the C-6 position of the internal α1-3 mannose (6F-Man9 and 2,6F-Man9) compromised binding across all DC-SIGN protein variants. This is consistent with crystal studies showing that the 6-C position of internal mannose is important to glycan recognition as the hydroxyl forms a water-mediated bond with Asp367, as suggested by the crystal structure of DC-SIGN complexed with a Man3GlcNAc2 glycan core.^21^ A recent NMR study with a synthetic 2-deoxy-2-fluoro modification at the external mannose residues of an oligomannose (Man9 without the two GlcNAc moieties) suggests that fluorination at the C-2 position of the terminal mannose moieties reduces the binding of the N-glycan to DC-SIGN.^22^1 Interestingly, no differences were observed among Man9 variants in their binding to cells expressing DC-SIGN (Fig. 4B). To validate the binding of observation made in LiNDA format, we tested Man9, 2F-Man9, 6F-Man9, and 2,6FMan9 to Raji DC-SIGN cells individually using multivalent display of these glycans with fluorescently labelled streptavidin (Fig S15). Results recapitulated the trend observed with recombinant DC-SIGN proteins, with natural Man9 exhibiting greater binding than fluorinated derivatives (Fig. 4A).

**Fig. 4.**
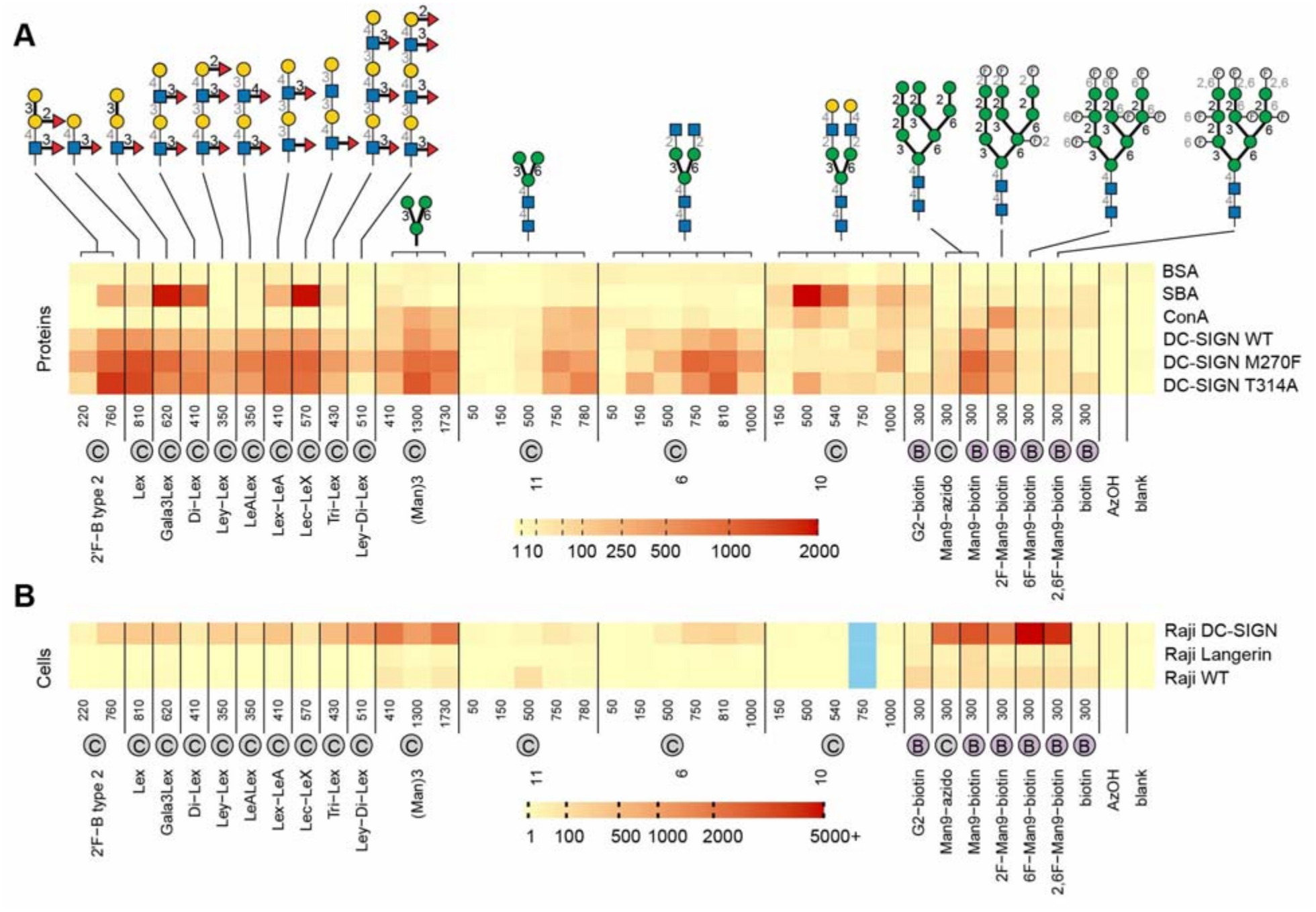
Non-covalent display of glycans on nanostructures. **(A)** Binding profile of LiNDA and LiGA to proteins as measured by NGS. **(B)** Binding profile of LiNDA and LiGA to cells as measured by NGS. B and C represent glycans linked to bacteriophages non-covalently (via a biotin tag) or covalently, respectively.

Motivated by binding of *N*-glycans to purified receptors expressed on the cell surface, we examined whether lipid nanoparticles (LNPs) could serve as an alternative architecture for non-covalent display of *N*-glycans. We synthesized DNA-containing LNPs displaying a biotin tag by adding DSPE-PEG-biotin in the LNP formulation and conjugated the Man9 glycan via neutravidin (Fig. 5A) to produce LNP-Man9 nanostructures. Binding of LNP-Man9 nanostructures to DC-SIGN-expressing Raji cells was comparable to that of phages displaying the same non-covalently linked Man9 glycan, as measured by qPCR (Fig. 5B). These results suggest that a wide range of nanostructures could be adapted as scaffolds for the non-covalent display of barcoded biomolecules, including other viruses and prospective DNA-barcoded cells displaying biotin or other affinity tags.

**Fig 5.**
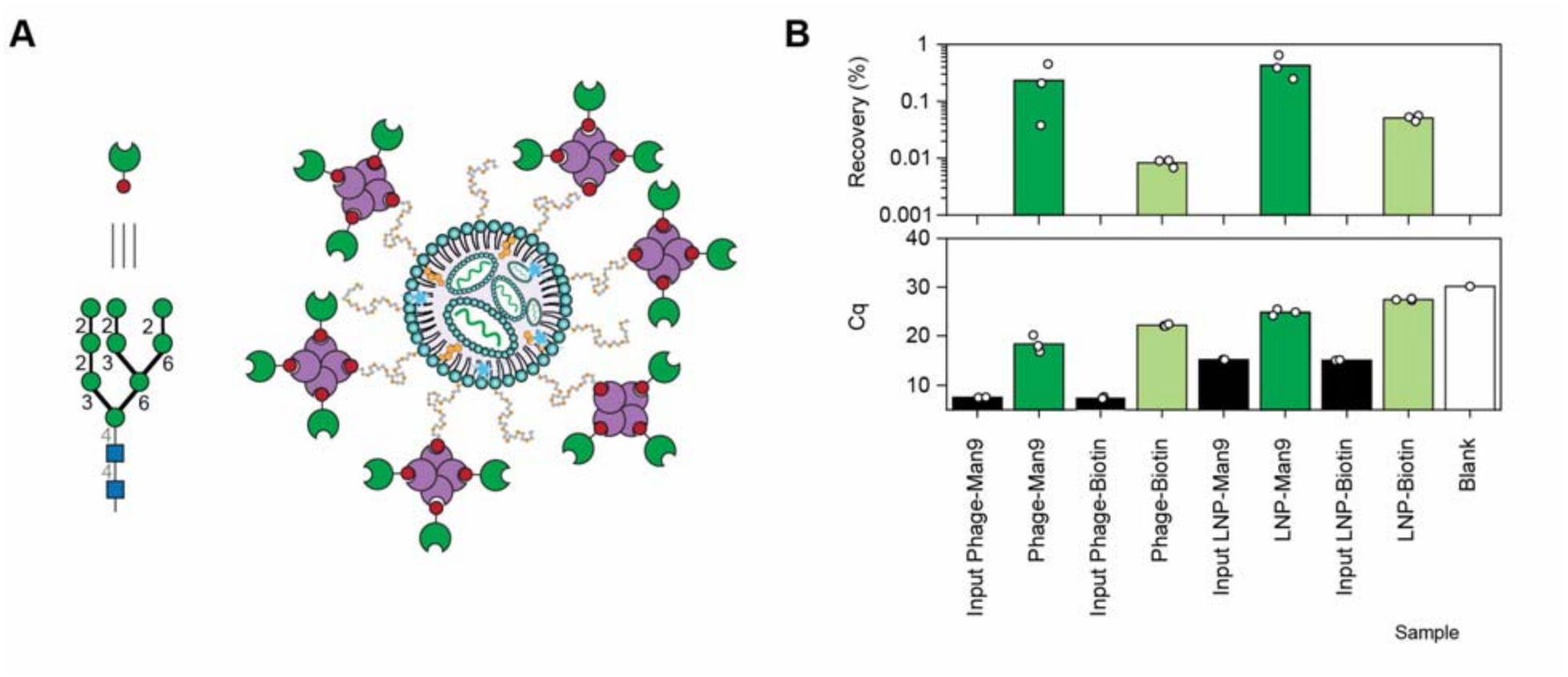
Non-covalent display of glycans on LNPs. **(A)** Scheme of non-covalent display of glycans on LNPs. **(B)** qPCR analysis of clonal glycan-containing nanostructures conjugates binding to DC-SIGN Raji cells. Binding is presented as phage recovery (%) relative to input (top) and corresponding Cq values (bottom). Blank denotes qPCR reactions containing no phage.

We present a highly multiplexed approach to profile any molecule on the cell surface using DNA-barcoded nanostructures. The technique is compatible with any biotinylated ligand, such as proteins, unnatural peptide, or glycan and expands the scope of previous libraries that rely on a single class of biomolecule. Although this capacity was not explored in the current study, the modularity of this approach enables the assembly of hybrid nanostructures displaying multiple ligands on the same nanoparticle. Such hetero-multivalent displays, which have already been exploited for therapeutic applications,^23, 24^ could enhance selectivity and potency of these nanostructures toward specific cell types.

A distinctive advantage of LiNDA is its capacity for *in vivo* glycan profiling, which is not possible using conventional technologies such as standard glass-based arrays, for example. We demonstrated that the binding patterns observed *ex vivo* are mostly reproducibly captured *in vivo*.

This observation highlights the robustness of our system in capturing biological interactions *in vivo* and open new opportunities for multiplexing and systemic interrogation of glycan–lectin interactions within intact biological environments. Moreover, because our modular strategy leverages commercially available biotinylated lectins, the platform can be readily expanded to incorporate a broad repertoire of GBPs. This will open new possibilities to assess a vast range of GBP-glycan interactions and also enable potential biomedical applications such as tissue targeting and biomarker discovery.

LiNDA provides a general and highly sensitive strategy to functionalize and characterize nanostructures for targeted delivery. Because the platform relies on biotin-neutravidin interactions, virtually any potential biotinylated nanostructure, including LNPs, viral particles, protein assemblies or DNA origamis, can be conjugated to defined ligands for cell-specific targeting without altering the underlying carrier. More importantly, DNA encoding of nanostructures enable direct detection of aggregate and nanostructure size distribution at an attomolar scale, and facilitates the study of these aggregate regiments on binding and tissue distribution *in vivo*. This sensitivity is order of magnitude lower than conventional biophysical techniques. Together, these attributes position LiNDA as a powerful technology for targeted delivery.

## Material and Methods

### Materials and general information

Chemical reagents were purchased from Sigma-Aldrich and Thermo-Fischer Scientific unless noted otherwise. NanoDrop^TM^ and Qubit^TM^ (ThermoFischer) were used to measure the quantify the concentration of DNA solutions and Qubit^TM^ (ThermoFischer) was used to quantify the concentration of protein solutions. Next-generation sequencing was performed at the Molecular Biology Service Unit (University of Alberta) using an Illumina NextSeq500 system. All DNA primers were ordered from Integrated DNA technologies. The U937 were obtained as described by Jung et al. ^25^. Biochemical reagents were purchased from Thermo Fischer Scientific unless noted otherwise. HEPES buffer contains 20 mM HEPES, 150 mM NaCl, 2 mM CaCl_2_, pH 7.4. PBS buffer contains 137 mM NaCl, 10 mM Na_2_HPO_4_, 2.7 mM KCl, pH 7.4.

### Analysis of the biotinylation of phage samples by MALDI-TOF mass spectrometry

Sinapinic acid matrix (Sigma, D7927) was formed by deposition of two layers: layer 1 (10 mg ml^−1^ sinapinic acid in acetone:methanol, 4:1) and layer 2 (10 mg ml^−1^ sinapinic acid in acetonitrile:water, 1:1, with 0.1% TFA). In a typical sample preparation, 2 μL of phage solution in PBS was combined with 4 μL of Layer 2, then 0.7 μL of Layer 1 was deposited. Once completely dry, 1.5 μL of the Layer 2+phage mixture was deposited on top. Spots were washed with 10 μl water with 0.1% TFA. MS-MALDI-TOF spectra were recorded on the AB Sciex Voyager Elite MALDI mass spectrometer equipped with a MALDI-TOF pulsed nitrogen laser (337 nm) (3-ns pulse up to 300 µJ per pulse) operating in full-scan MS in positive ionization mode.

Raw MALDI *.TXT files were plotted with the plotMALDI.m MATLAB script, available in the Supplementary Data. To estimate the fraction of biotinylated pVIII proteins, let a be the height of the non-biotinylated pVIII peak, and let b be that of the biotinylated pVIII peak. Then the total amount of pVIII is a + b, and b × (a + b)−1 is the fraction of biotinylated pVIII molecules. The absolute copy number of glycosylated pVIII proteins was calculated by multiplying the biotinylated pVIII fraction by 2,700 and rounding to the nearest ten.

### Chemical modification of phage clones with streptavidin/neutravidin to build LiNDA components

A solution of SDB phage (10^12^ PFU/ml in PBS) was combined with biotin-PEG_4_-NHS ester (ChemPrep Cat. 271611) (10 mM in DMSO) to afford a 0.01 - 3 mM concentration of biotin-PEG_4_-NHS ester in the reaction mixture, which typically yields 0.37-100% of pVIII modification after 30 min of incubation (φ-biotin). Reaction was quenched with 100 mM glycine. After conjugation of biotin, phages were purified using PEG/NaCl precipitation by simply adding 1/5 volume of 20% PEG 8,000/2.5 M NaCl solution to the reaction mix. After 1 hour on ice, the solution was centrifuged at 16,000*g* for 10 min, supernatant was removed and the pellet was resuspended in PBS buffer. Chemical reactions were verified and quantified by MALDI-TOF MS as described in the previous section. Solution of 10:1 Streptavidin:Cy5-Streptavidin (Promega Cat. Z7041 and Invitrogen Cat. SA1011, respectively) or Neutravidin (Thermo Scientific^TM^ Cat.31055) in PBS was added to the solution of φ-biotin phages to afford a 0.25 - 25 µM concentration of Streptavidin:Cy5-Streptavidin/Neutravidin. The solution was further incubated 1 h at room temperature protected from light to yield φ-SA phages/φ-NA phages. In cases where SA was removed from the solution, 1/5 volume of 20% PEG 8,000/2.5 M NaCl solution was added and the solution was kept for 1 h on ice. The solution was then centrifuged at 16,000 g for 10 min at RT and the pellet was resuspended in PBS buffer.

### Conjugation of biotinylated lectin to phage

All conjugations were performed at room temperature for 1 hour. 5.10^9^ PFU/mL solution of phage and low micromolar concentrations of lectin were mixed in PBS buffer. Protein and phage concentrations were estimated using Qubit^TM^ and qPCR, respectively.

### Gel electrophoresis and in-gel fluorescence detection of SA-Cy5

Protein conjugation was analyzed on 10% Bis-Tris SDS-PAGE gel with MOPS running buffer. Resolving gel was made using 10% (w/v) acrylamide, 0.27% (w/v) bis-acrylamide, 0.36 M bis-tris pH 6.6, 0.06% (w/v) APS and 0.0025% (v/v) TEMED. Stacking gel was prepared with 4.98% (w/v) acrylamide, 0.13% (w/v) bis-acrylamide, 0.36 M bis-tris pH 6.6, 0.08% (w/v) APS and 0.004% (v/v) TEMED. For MOPS running buffer, 50 mM MOPS, 50 mM Tris, 1 mM EDTA, 0.1% (w/v) SDS and 5 mM sodium bisulfite were used. Samples were run at 35 mA. The gel was imaged using a ChemiDoc^TM^ Imaging System (BioRad). After imaging, SDS-PAGE was stained with 0.3% (w/v) Coomassie R-250, 10% (v/v) methanol and 10% (v/v) acetic acid for 1 h and distained overnight with 10% (v/v) methanol / 10% (v/v) acetic acid solution.

### Biotinylated N-glycans

The biotinylated complex type and high-mannose type N-glycans were synthesized by coupling of the corresponding N-glycan carrying a free amino group in the aglycon portion with an NIH ester of biotin. The detailed synthesis of the fluorinated Man9GlcNAc2 derivatives (2F-Man9, 6F-Man9, and 2,6F-Man9) will be reported separately in due course.

### Binding of LiNDA components to glycans on the cell surface

Cells were aliquoted into FACS tubes (Corning, 352054), which afforded 1 million cells per FACS tube for replicate samples. Cells were centrifuged at 300 g for 5 min and cell pellets were resuspended in incubation buffer (1% BSA in HEPES buffer) at 10^7^ cells per ml. Thereafter, phages were added to each FACS tube at 10^7^ PFU and incubated on ice for 1 h. After incubation, the cells were gently vortexed, and wash buffer (3 mL, 0.1% BSA in HEPES buffer) was added to each FACS tube using a serological pipette. The solution was centrifuged at 300 *g* for 5 min at 4 °C in a swinging bucket rotor. The supernatant was decanted by inverting the FACS tubes and blotting on a Kimwipe. Two additional washes were performed: during each wash, the tube was filled with 3 mL of wash buffer, gently vortexed to mix, centrifuged, and inverted to discard the supernatant in the same manner as described above. After the last wash, the pellet was resuspended in 100 μL of wash buffer and subjected to proteinase treatment following protocol described in section “*Extraction of phage DNA from cell pellet*”.

### Panning of LiNDA in mice

All the procedures and experiments with mice were approved (AUP00002467) by the UAlberta Animal Care and Use Committees (ACUC). The protocol was approved as per the Canadian Council on Animal Care (CCAC) guidelines. All mice were maintained in pathogen-free conditions at the University of Alberta breeding facility. For *in vivo* profiling, animals were injected with LiNDA in the tail vein (0.1 mL, 10^9^ PFU/mL in PBS). 10-12 weeks old of male C57BL/6J mice were used for this study. For *ex vivo* profiling, there was no injection. After 20 min, peripheral blood was collected via the tail vein. Immediately afterwards, they were induced and underwent perfusion under anesthesia. Organs and tissue (liver, spleen, tibia and femur) were collected after perfusion and stored in cold PBS. Liver and spleen were homogenized using a 70 mm cell strainer and washed with 5 mL cold PBS. Bone marrow cells were collected from tibia/femur. Excess muscle fibers were removed from the bones using forceps and small scissors. Both ends of the bones were cut with a scalpel or sharp scissors. Cells were flushed out from bones using a 25 G needle with a syringe containing 5 mL cold PBS. Homogenized cells were centrifuged at 300 *g* for 5 min and pellet was resuspended in 5 mL cold RBC lysis buffer for 5 min at room temperature. 10 mL of cold PBS was then added to stop the lysis. Cells were centrifuged at 300 *g* for 5 min, resuspended in FACS buffer and submitted to proteinase K treatment following the protocol described in the section ‘‘*Extraction of phage DNA from cell pellet’’*. Phage DNA isolated from homogenized tissues were amplified by PCR using the protocol described in the “PCR protocol section”. For *ex vivo* profiling, mice blood and cells were incubated with LiNDA for 1h on ice prior to washing and proteinase K treatment. Released phage DNA from each organ and plasma was quantified by qPCR.

### Isolation of immune cells from murine spleen

Homogenized mice spleen was prepared following protocol described in the section “*Panning of LiNDA in mice”.* The pellet was washed with FACS buffer and stained with an antibody cocktail on ice for 30 min protected from light. The following antibody cocktail was used: mCD3 (FITC, clone 17A2, Invitrogen Cat No.11-0032-80, 1:100) and mCD19 (APC, clone eBio1D3, Invitrogen Cat No. 17-0193-80, 1:100). Cells were washed twice with FACS buffer and resuspended in FACS buffer containing DAPI viability stain (1:100 v/v). Fluorescence-activated cell sorting (FACS) was performed on a Sony MA900 cell sorter (Faculty of Medicine & Dentistry Flow Cytometry Facility, University of Alberta) and sorted cells were collected in FACS tubes containing 500 μL of 1:1 PBS:FBS. LiNDA was either injected into mice prior to processing (pre-harvesting incubation) or added after FACS (post-sorting incubation).

### Extraction of phage DNA from cell pellet

Cell pellet from panning experiment containing ∼10^6^ cells was resuspended with 50 μL 0.1 mg/mL RNase A in 1x Phusion® HF reaction buffer (NEB, Cat. B0518S). Cells were vortexed at maximum speed for 1 min. The suspension was centrifuged at 500 *g* for 3 min and the supernatant was then transferred to a clean Eppendorf^TM^ tube. 1 μL of 1% Proteinase K solution was added and the solution was incubated at 56 °C for 10 min. Proteinase K was inactivated after incubation at 97 °C for 3 min. Solution was centrifuged at 16,000 *g* for 1 min and the supernatant was used as the template for qPCR/PCR.

### qPCR protocol

2 μL volume of DNA template from section “*Extraction of phage DNA from pellet*” was amplified in a total volume of 20 μL with 1X of 2X qPCR Master Mix (MBSU, University of Alberta), 0.5 μM forward primer (P1) and 0.5 μM reverse primer (P2) (Table S1); Amplification of ssDNA from LNP was performed using 0.5 μM forward primer (P3) and 0.5 μM reverse primer (P4) (Table S1). The 2X qPCR Mastermix (*Dynamite*) used in this study is a proprietary mix developed and distributed by the Molecular Biology Service Unit (MBSU), in the department of Biological Science at the University of Alberta, Edmonton, Alberta, Canada. It contains Tris (pH 8.3), KCl, MgCl_2_, glycerol, tween 20, DMSO, dNTPs, ROX as a normalizing dye, SYBR Green (Molecular Probes) as the detection dye, and an antibody inhibited Taq polymerase. The reaction was run in Bio-Rad C1000 Thermal cycler CFX96 Real Time System using the following thermocycler settings: (1) 95 °C for 3 min, (2) 95 °C for 10 s, (3) 60 °C for 20 s, (4) 72 °C for 10 s (with picture), (5) repeat steps 2–4 for 39 cycles, and (6) melting point step 65-95 °C (with picture).

### LNP synthesis

LNPs were produced via microfluidics mixing. Lipid components were dissolved in ethanol and sonicated for 10 min. DNA was diluted to the desired concentration in 25 mM sodium acetate buffer. HSW NORM-JECT 2/3 mL Luer-Lock syringes containing either the organic phase (lipid solution) or the aqueous phase (DNA solution) were connected to the microfluidics mixing chip. Organic and aqueous phases were mixed at 0.5 and 1.5 mL/min, respectively.

### PCR protocol and Illumina

In the 2-step standard PCR protocol, 20 μL volume of DNA template was amplified in a total volume of 50 μL with 1× Phusion buffer, 200 μM of each dNTP, 0.5 μM forward primer (P1), 0.5 μM reverse primer (P2) (Table S1), 2% (v/v) DMSO and 1 U Phusion High-Fidelity DNA polymerase (NEB, M0530S). Cycling was performed using the following thermocycler settings: (1) 95 °C for 5 min, (2) 95 °C for 10 s, (3) 50 °C for 30 s, (4) 72 °C for 20 s, (5) repeat steps 2–4 for 30 cycles. The product from 1^st^ PCR step was used in the next PCR amplification step to prepare samples for Illumina sequencing. The protocol was adapted from Sojitra et al^5^ with minor modifications. 2.5 μL volume of DNA template from first-step PCR was amplified in a total volume of 25 μL with 1× Phusion buffer, 200 μM of each dNTP, 0.5 μM forward barcoded primer (P5), 0.5 μM reverse barcoded primer (P6) (Table S1), and 0.5 U Phusion High-Fidelity DNA polymerase (NEB, M0530S). Cycling was performed using the following thermocycler settings: (1) 95 °C for 5 min, (2) 95 °C for 10 s, (3) 50 °C for 30 s, (4) 72 °C for 20 s, (5) repeat steps 2–4 for 20 cycles.

PCR products were quantified with a 2% (w/v) agarose gel in Tris–borate–EDTA buffer at 100 V for ∼35 min using a 1 Kb Plus DNA ladder. PCR products that contained different indexing barcodes were pooled, allowing 40 ng of each product in the mixture. The mixture was purified using Nucleospin® Gel and PCR clean-up kit (Macherey-Nagel # 740609), quantified by Qubit (Thermo Fisher), and sequenced using the Illumina NextSeq paired-end 500/550 High Output kit version 2.5 (2 × 75 cycles). Data was automatically uploaded to the BaseSpace Sequence Hub. The processing of data is described in the section “*Processing of Illumina data*”

### General data processing methods

In NGS sequencing, the reads with length above or below 96 base pairs, were systematically excluded from all analyses. NGS Reads that could not be mapped to specific DNA-barcodes or their neighbors (Hamming distance = 1) were excluded from all of the analyses. Data analysis was performed in Python. The FC-analysis assumed that the group of either φ-blank phages does not bind to test samples. All other lectin FC ratios were normalized to φ-blank. Core processing scripts are available as part of the supplementary information (Data S1) or on GitHub. To assess the significance of a lectin binding in a specific experiment the FC analysis of the levels of the DNA barcode associated with that lectin in “test” sets of DNA reads was compared to the levels of the same barcode in naïve library or “input” data set. Reads in the input dataset were averaged when more than one input sample was sequenced. Means of input were not used to calculate the statistics of the data. Prior to FC-analysis, “test” and “input” data sets were retrieved from the http://48hd.cloud/ server as tables of DNA sequences, and raw sequencing counts/ DNA reads that could not be mapped to any entries in the LiNDA dictionary were discarded.

### Processing of Illumina data

The processing of FASTQ files downloaded from BaseSpace™ Sequence Hub to reads and frequencies of lectins were performed as previously described.14, 33 A LiNDA-specific lookup table was used to convert the identified SDB to lectin and display density (Data S3). Translated files with raw DNA reads, raw counts, and mapped lectins were uploaded to the https://48hd.cloud/. server. All LiNDA sequencing data is publicly available at this location. Each experiment has a unique alphanumeric name (e.g., 20250404-1728LXooBO-GL, see Table S2).

## Supporting Information

MALDI spectra, fluorescent measurements, and qPCR plots of phage aggregates (Fig. S1 to Fig. S6, Fig. S14); glycan-binding profile using LiGA (Fig. S7 to Fig. S9); flow cytometry (Fig. S9-S11, Fig. S15); *in vivo* binding profile (fig. S12); structure of biotinylated glycans (Fig. S13); list of oligos (Table S1); list of LiNDA and LiGA mixtures (Table S2). (PDF)

## Acknowledgments

We thank the staff at the University of Alberta mass spectrometry facility (Chemistry Department) for help with MALDI analysis and S. Dang at the Molecular Biology Service Unit for assistance with Illumina sequencing. We thank L. Willis for providing the EndoN_DM_ protein and S. Malaker for providing the StcE E447D protein.

## Funding

Natural Sciences and Engineering Research Council of Canada (RGPIN-2022-04484 to RD and RGPIN-2018—03815 to MSM)

Canadian Institutes of Health Research (#180445 to RD)

Glyconet (CR-29 and TP-22 to RD)

Alberta Innovates Strategic Research Projects (to RD)

Mitacs Elevate (to GML).

NIH grant R01AI155716 (to LXW)

## Author contributions

Conceptualization: GML, RD Methodology: GML, RD

Investigation: GML, CYY, ZJ, SG, XW, XQ, TA, JC Visualization: GML, RD

Funding acquisition: GML, RD

Project administration: GML, RD Supervision: RD

Writing – original draft: GML, RD

Writing – review & editing: GML, CYY, XQ, CR, SAM, LW, LXW, MSM, RD

## Competing interests

RD is shareholder of the start-up company 48Hour Discovery Inc. that licensed the patent application (WO2018141058A1) describing LiGA technology. All other authors declare they have no competing interests.

## Data and materials availability

All data are available in the main text or the supplementary materials. Raw deep-sequencing data are publicly available at 48hd.cloud with data-specific URLs listed in table S2. Python scripts were deposited at https://github.com/derdalab/linda

## TOC

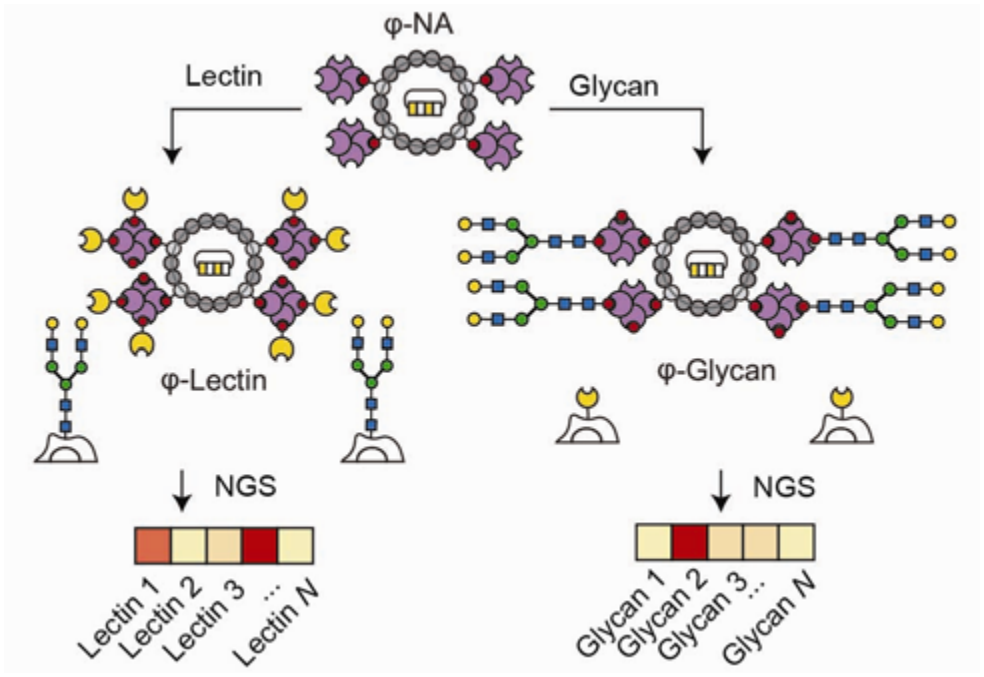

## Notes

https://github.com/derdalab/linda

