## Supporting Information for "DNA-encoded non-covalent multivalent architectures enables investigation of multivalent protein-glycan recognition *in vivo*"

**Affiliations:**

*Corresponding author. Email: ratmir@ualberta.ca

**This PDF file includes:**

Figs. S1 to S15

Tables S1 to S2

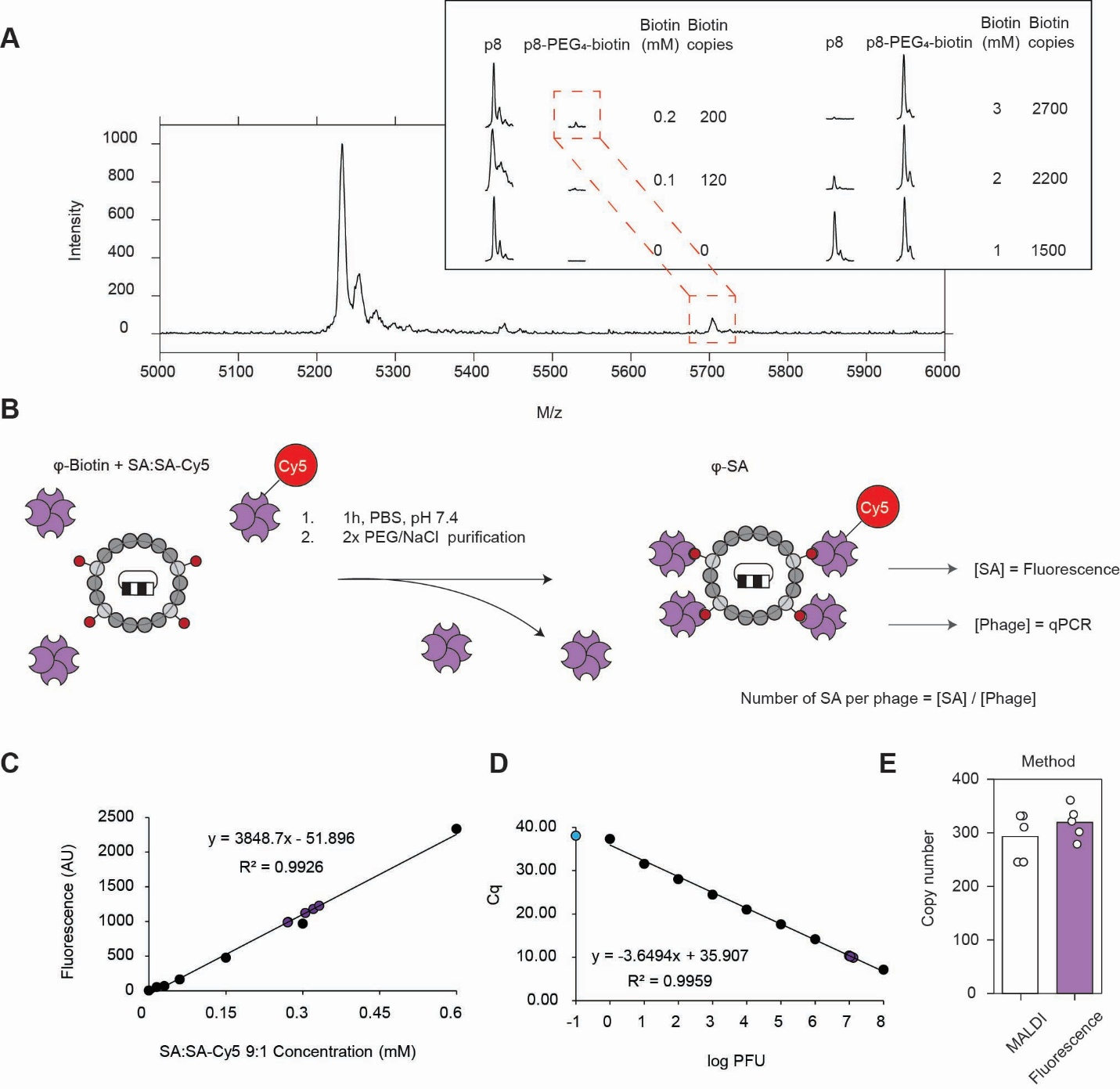

Fig. S1. **Synthesis and quantification of streptavidin-displaying phages. (A)** MALDI spectra of φ-biotin synthesis under various biotin concentrations. **(B)** Fluorescently-labeled streptavidin is used to quantify the amount of streptavidin copies per phage virion. Dividing phage fluorescence by the concentration of phage as measured by qPCR gives the total number of streptavidin copies as absolute values. (C) Calibration curve of SA-SA-Cy5 protein. (D) Calibration curve of phages. In D-E, black dots represent standards, and purple dot represents values obtained for samples. Blue dot represents Cq of a sample containing no phages (blank sample). (E) Copy number of biotins and streptavidin per phage virions as measured by MALDI and fluorescence, respectively. Values represent mean of *n* = 5. All *n* values are independent biological replicates.

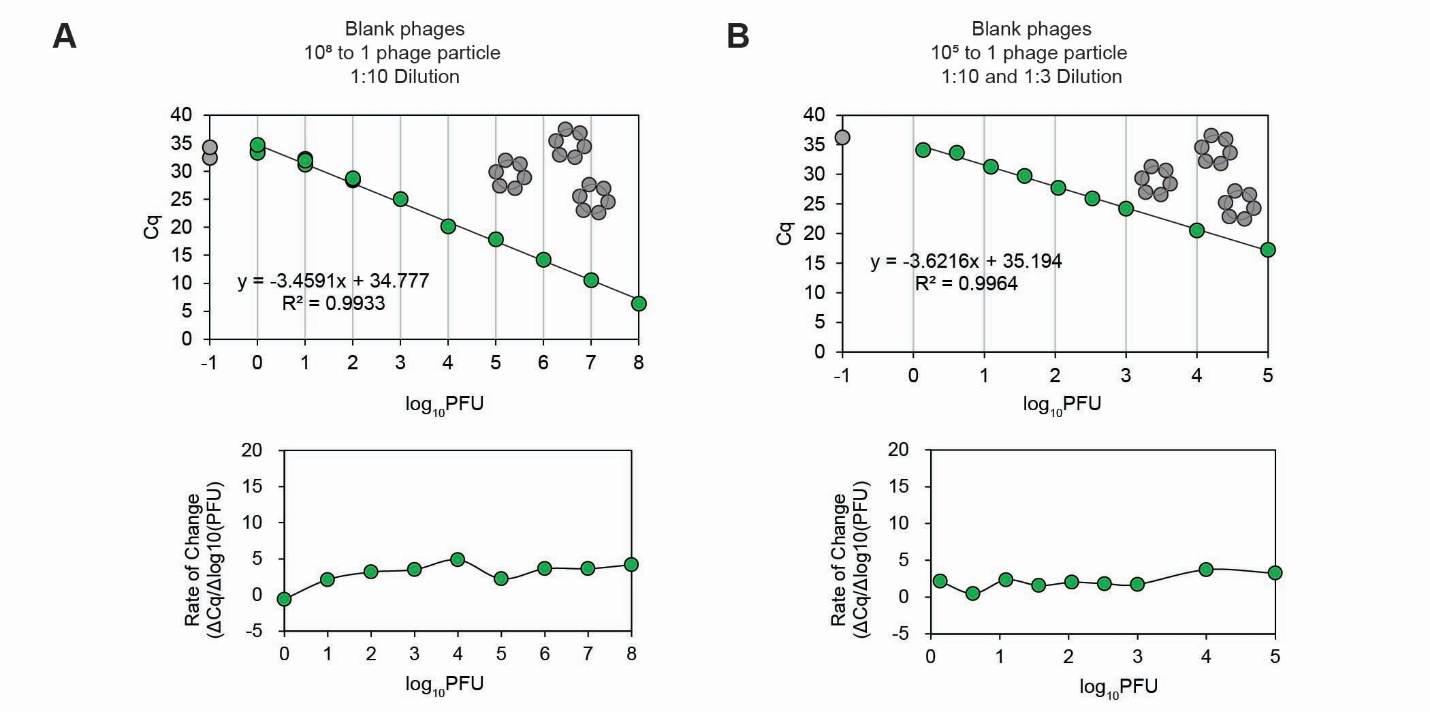

Fig. S2. Serial dilutions of unmodified phages. (A) qPCR plot and first derivative of the outcome from 10^8^ to 10^0^ of unmodified phages at 1:10 dilutions. (B) qPCR plot and first derivative of the outcome from 10^5^ to 10^0^ phages at 1:3 and 1:10 dilutions.

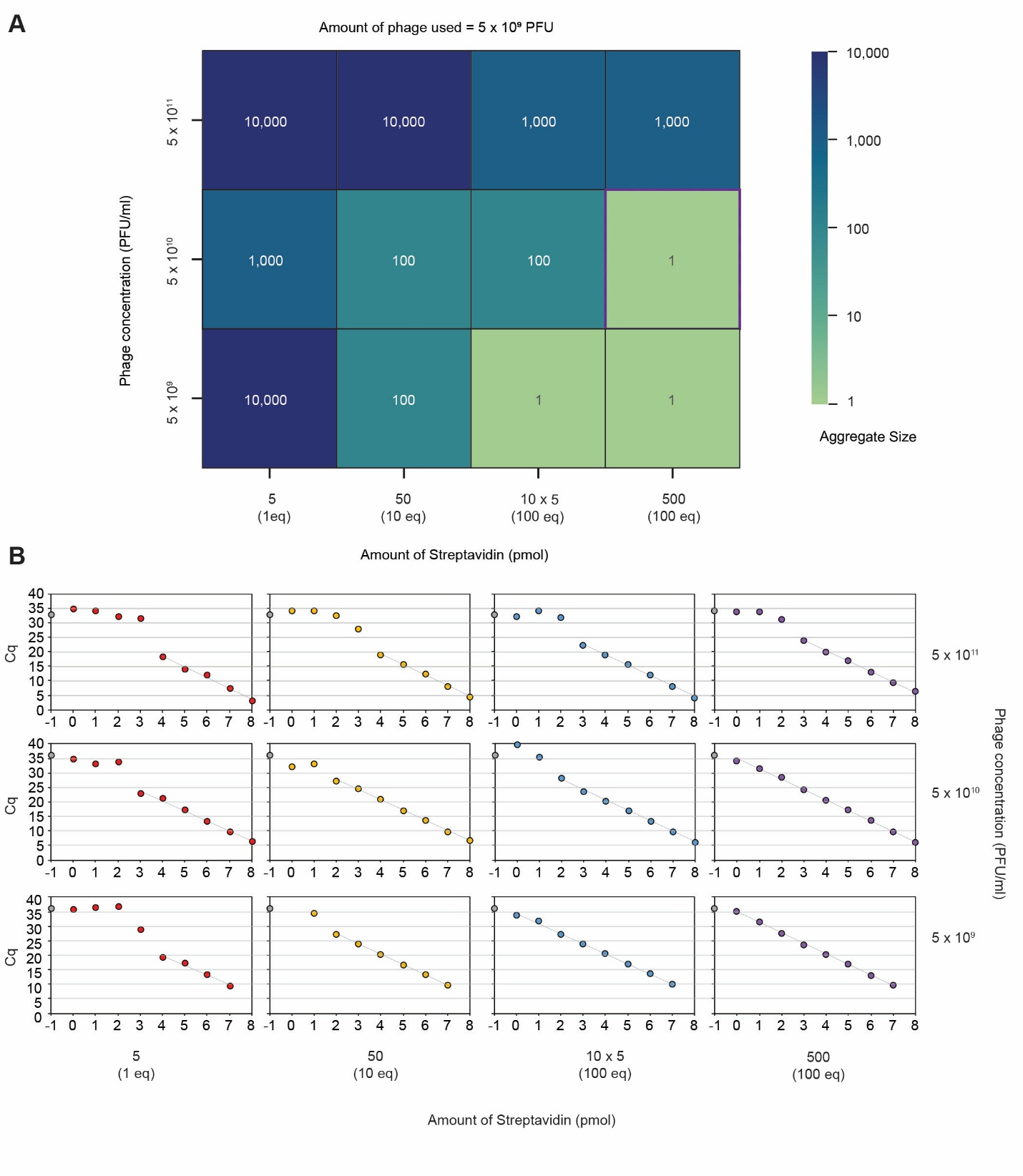
Fig. S3. Phage diagram of aggregate regimens. (A) Heatmap of relationship between phage/SA concentration and the size of aggregate as measured by qPCR. (B) Original qPCR plots used to generate heatmap. SA amount ranged from 5 to 500 pmol and total amount of phage used in the reaction ranged from 5x10^9^ to 5x10^11^ PFU. Grey dot indicates Cq value for blank solution (no phage added). Each color represents one concentration of SA.

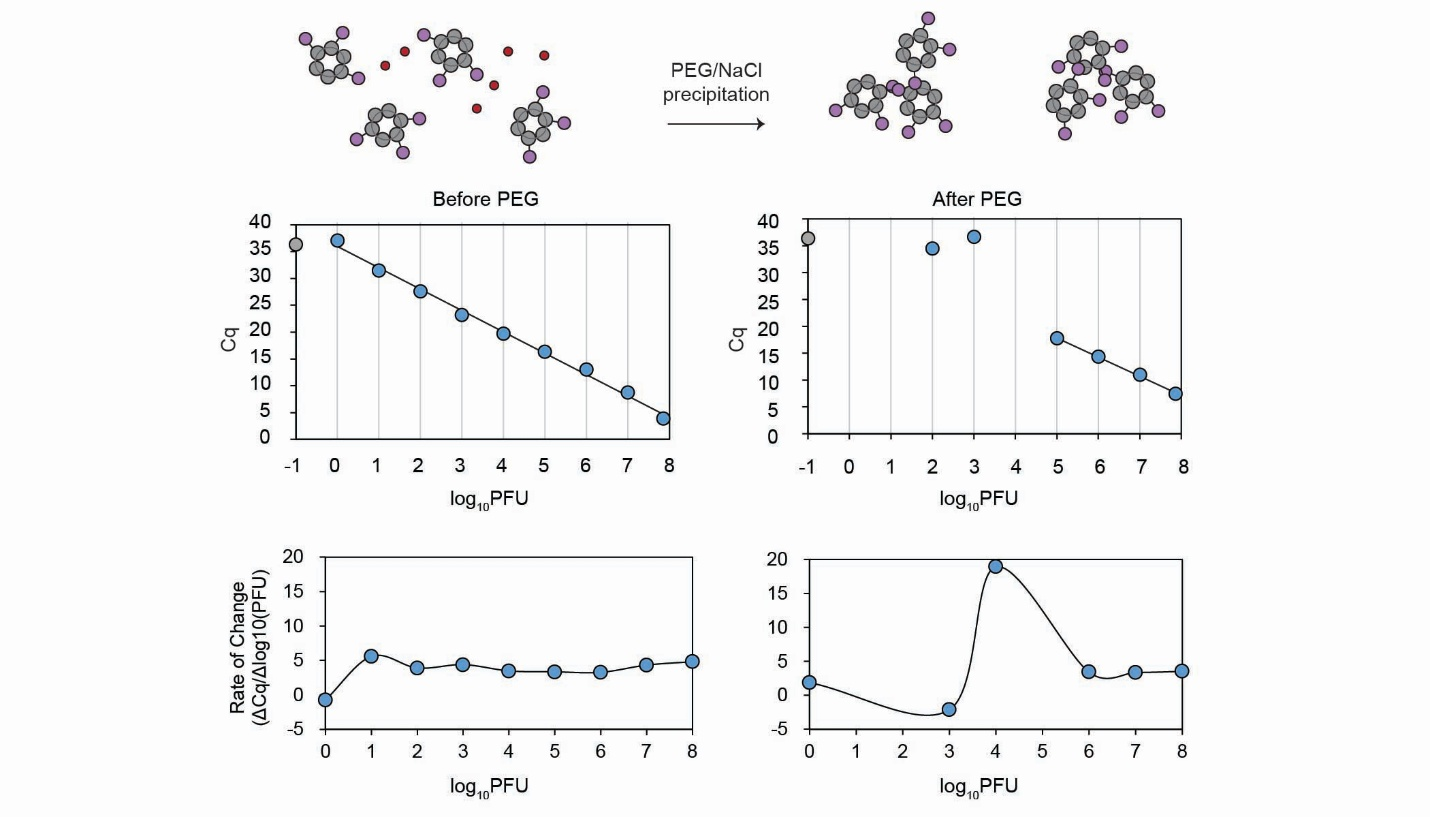

Fig. S4. Influence of PEG/NaCl precipitation on aggregate formation. qPCR plots show serial dilutions of φ-SA phages before (left) or after (right) PEG/NaCl precipitation.

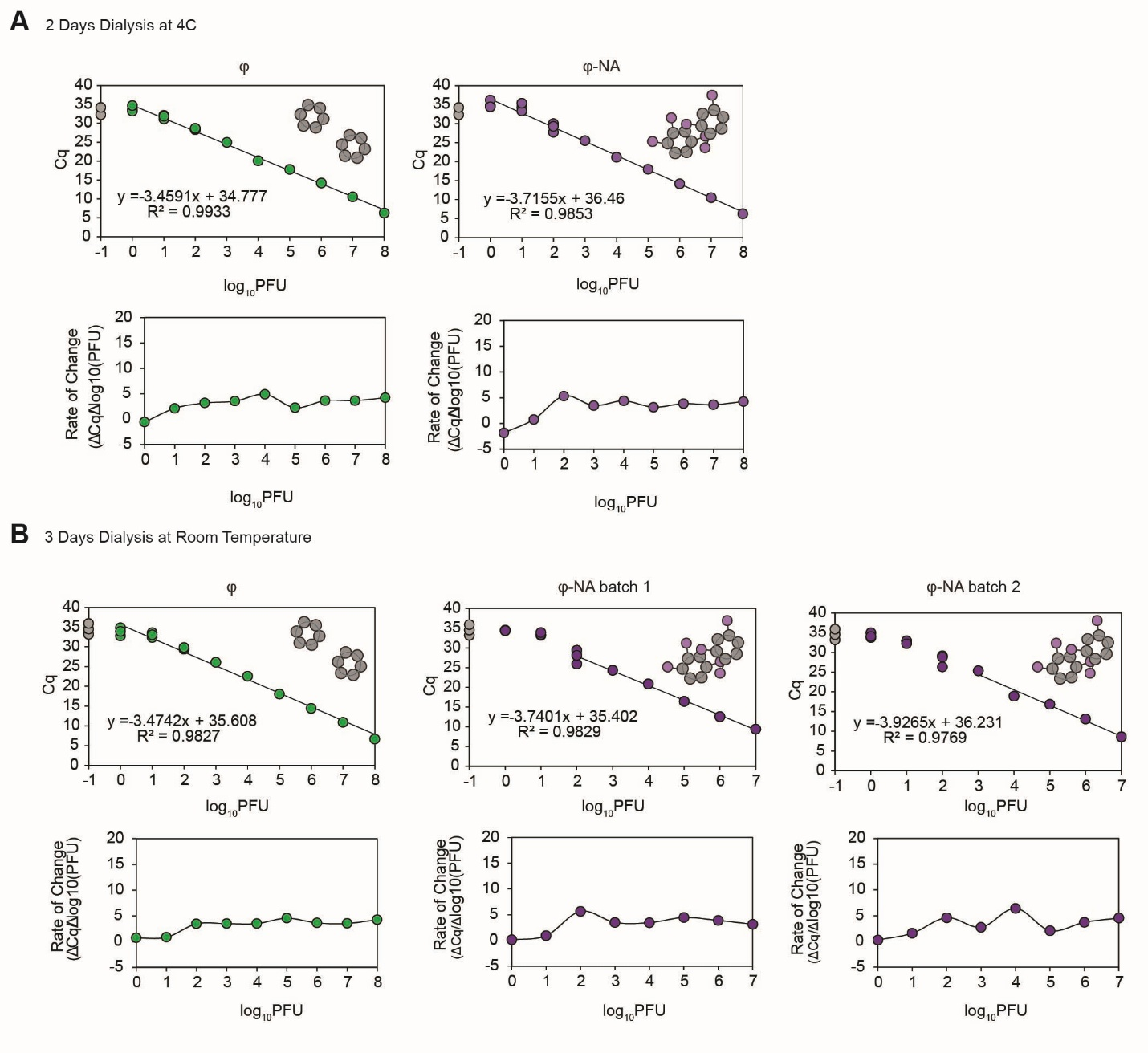

Fig. S5. Production of phage aggregates as a function of time and temperature. (A) qPCR plots show aggregates with 100 molecules after 2 days dialysis at 4C. (B) qPCR plots show aggregates with 100-10,000 molecules after 3 days dialysis at room temperature. Blank phages were used as a control. NA = neutravidin.

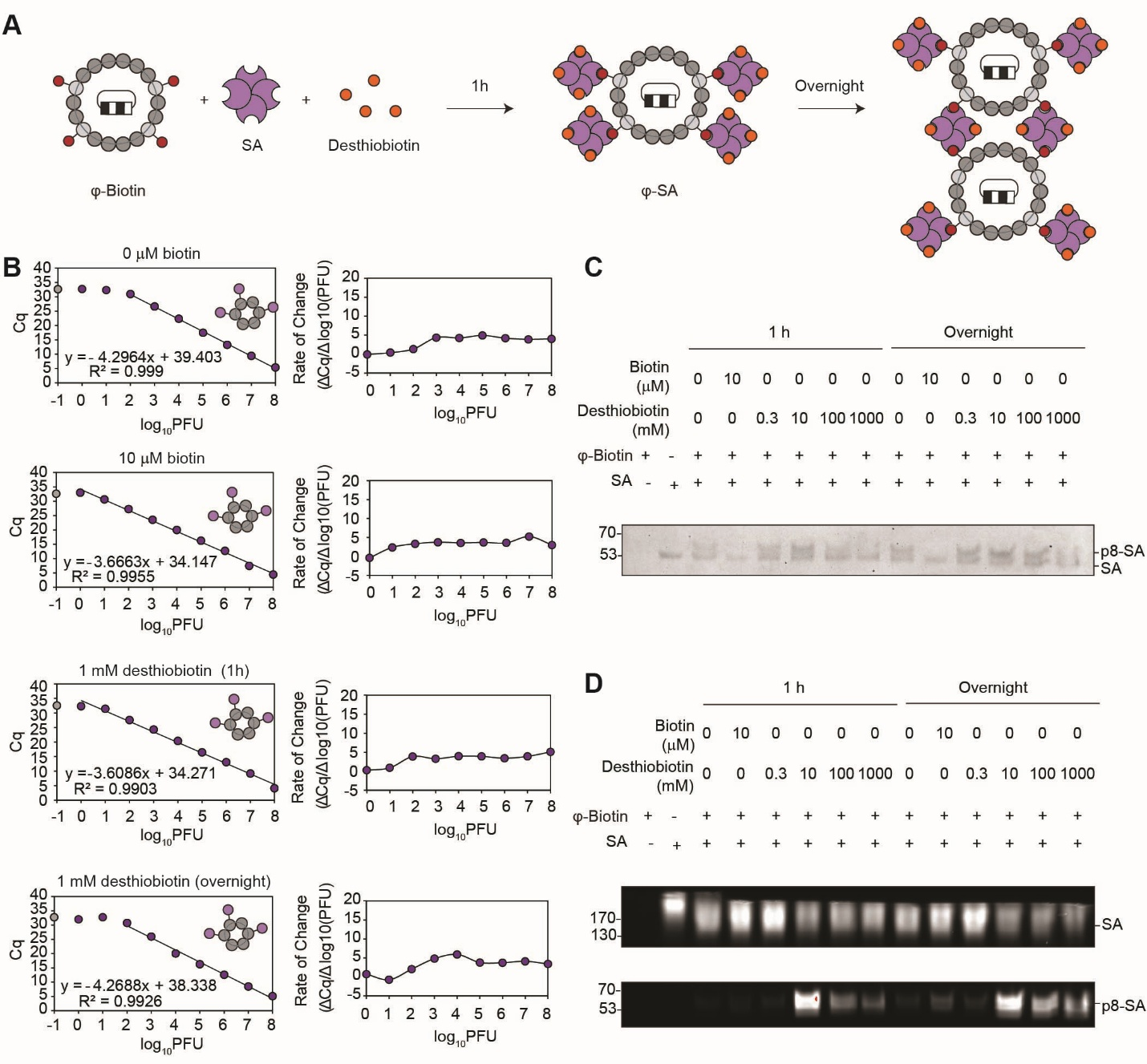

Fig. S6. Influence of D-desthiobiotin on aggregate formation. (A) Scheme of binding of SA to φ-biotin phages in the presence of desthiobiotin. (B) qPCR plots of serial dilutions of φ-biotin incubated with SA, SA pre-complexed with 10 μM biotin, and SA pre-complexed with 1 mM desthiobiotin for 1h and overnight. 10 eq of SA was incubated with phage at a concentration of 5x10^10^ PFU/ml. Grey dot indicates Cq value for blank solution (no phage added). (C) SDS-PAGE analysis of synthesis of φ-SA phages as a function of desthiobiotin concentration and incubation time. (D) In-gel fluorescence analysis of synthesis of φ-SA phages. φ-biotin phages were incubated with a solution of 9:1 SA-SA-Cy5.

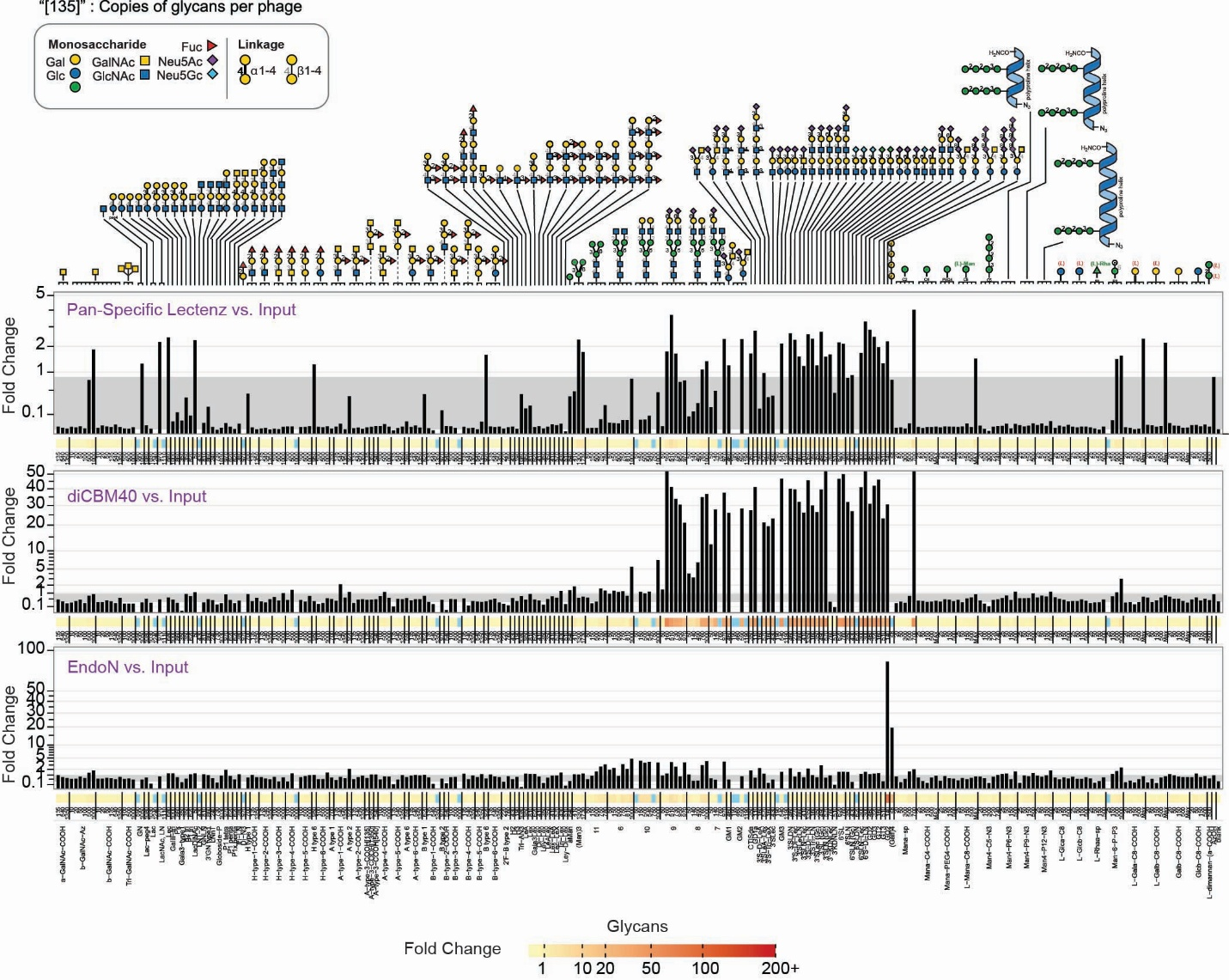

Fig. S7. Glycan-binding profile of lectins to LiGA. Image shows glycan profiling of biotinylated Pan-Specific Lectenz, diCBM40 and EndoN proteins, all of them representing sialic-acid binding lectins.

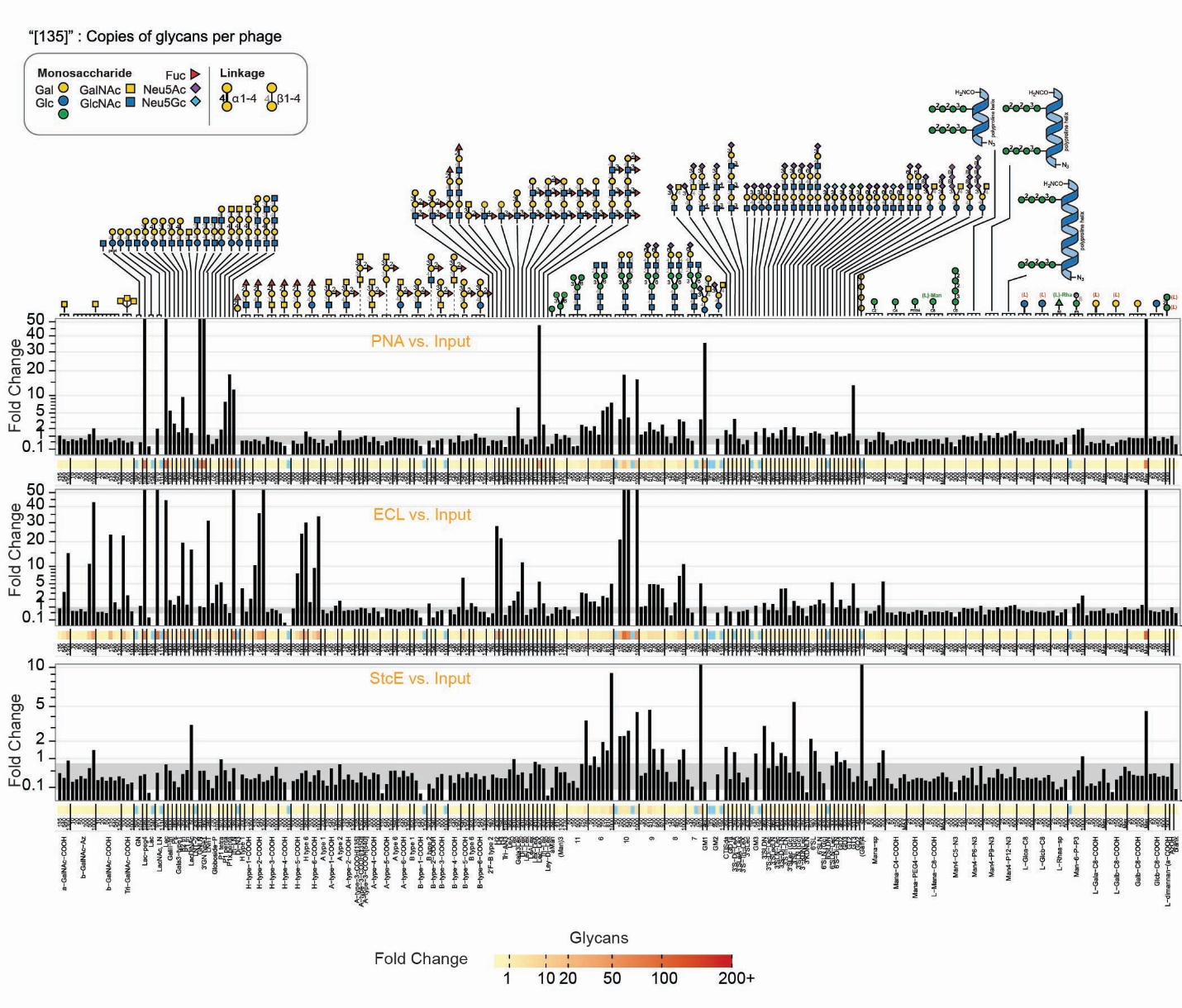

Fig. S8. Glycan-binding profile of lectins to LiGA. Image shows glycan profiling of biotinylated PNA, ECL and StcE lectins.

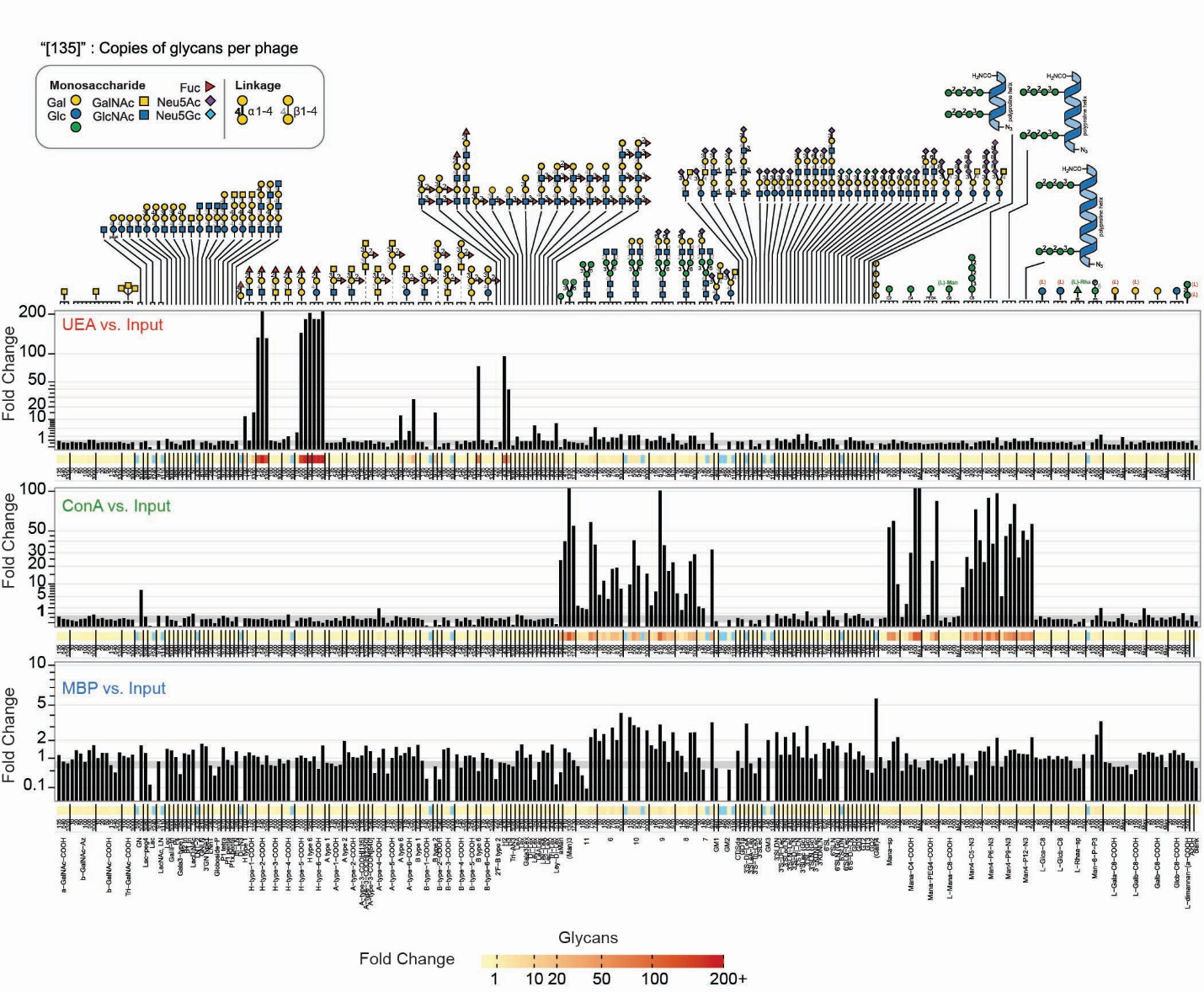

Fig. S9. Glycan-binding profile of lectins to LiGA. Image shows glycan profiling of biotinylated UEA, ConA and MBP lectins.

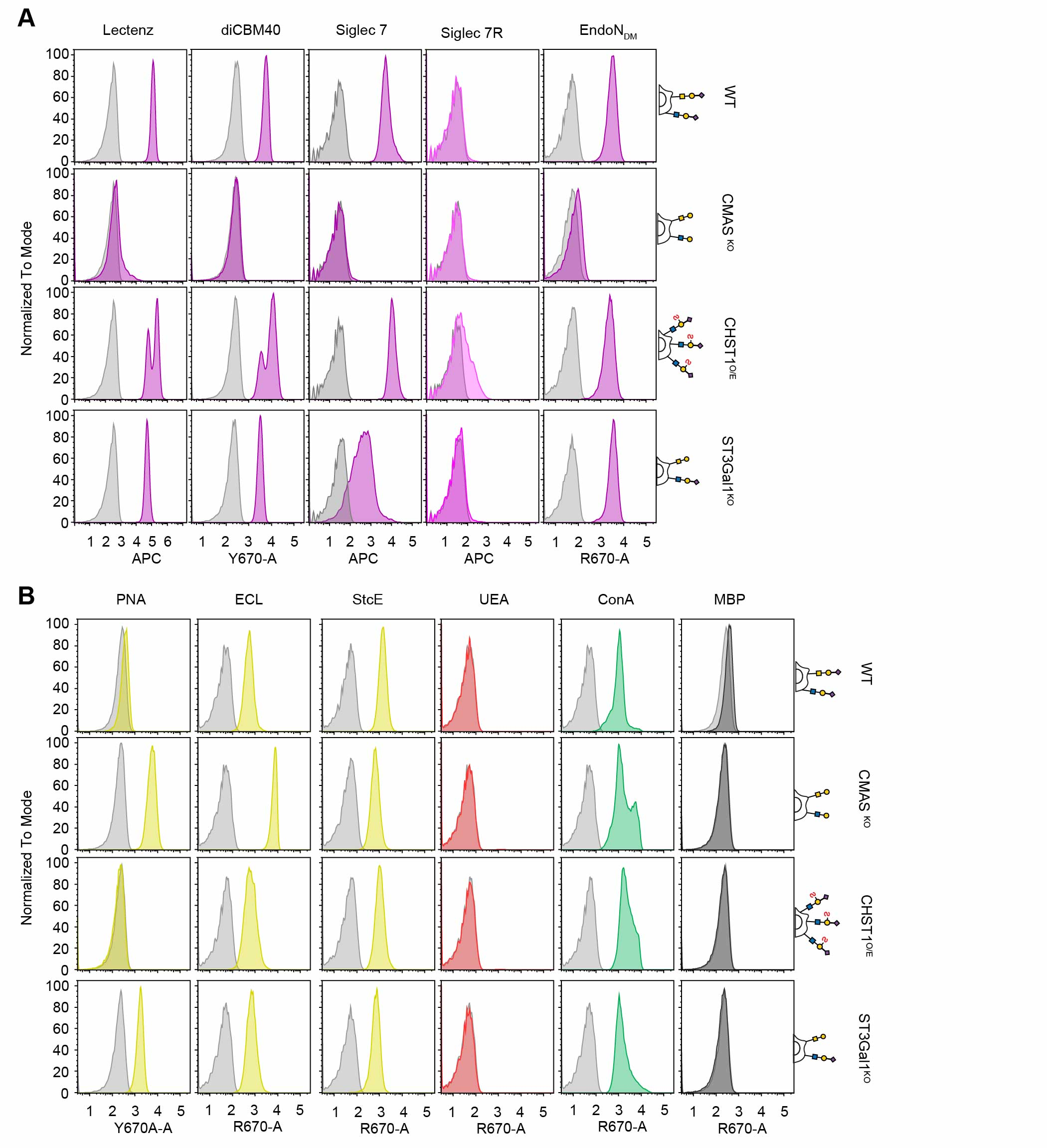

Fig. S10. LiNDA benchmarking using flow cytometry. Binding profile of biotinylated lectins to U937 cells as measured by flow cytometry. (A) Binding of sialic-acid binders (Pan-lectenz, diCBM40, Siglec-7, Siglec-7R, and EndoN_DM_) to WT, CMAS^KO^, CHST1^O/E^ and ST3Gal1^KO^ cells. (B) Binding of PNA, ECL, StcE, UEA, ConA and MBP to WT, CMAS^KO^, CHST1^O/E^ and ST3Gal1^KO^ cells. Fluorescently labeled streptavidin was used to measure binding.

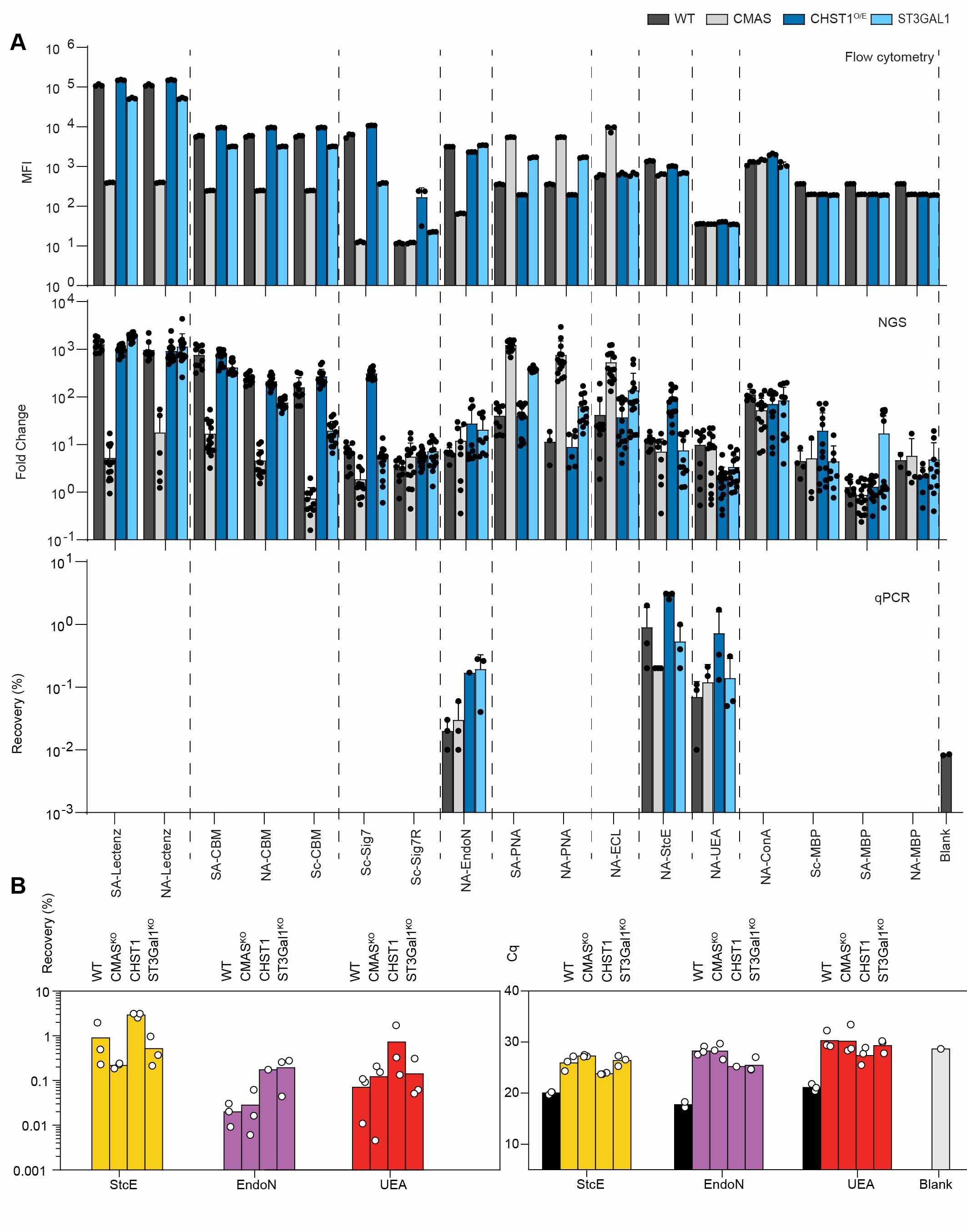
**Fig. S11. Comparison of lectin-phage conjugate binding measured as a clone or within a LiNDA library.** (A) Binding profiles of biotinylated lectins to U937 cells measured by flow cytometry, NGS (both reproduced from Fig. 2 D-E), and qPCR (B) qPCR analysis of clonal lectin-phage conjugates binding to WT, CMAS^KO^, CHST1^O/E^ and ST3Gal1^KO^ cells. Binding is presented as phage recovery (%) relative to input (top) and corresponding Cq values (bottom). Blank denotes qPCR reactions containing no phage.

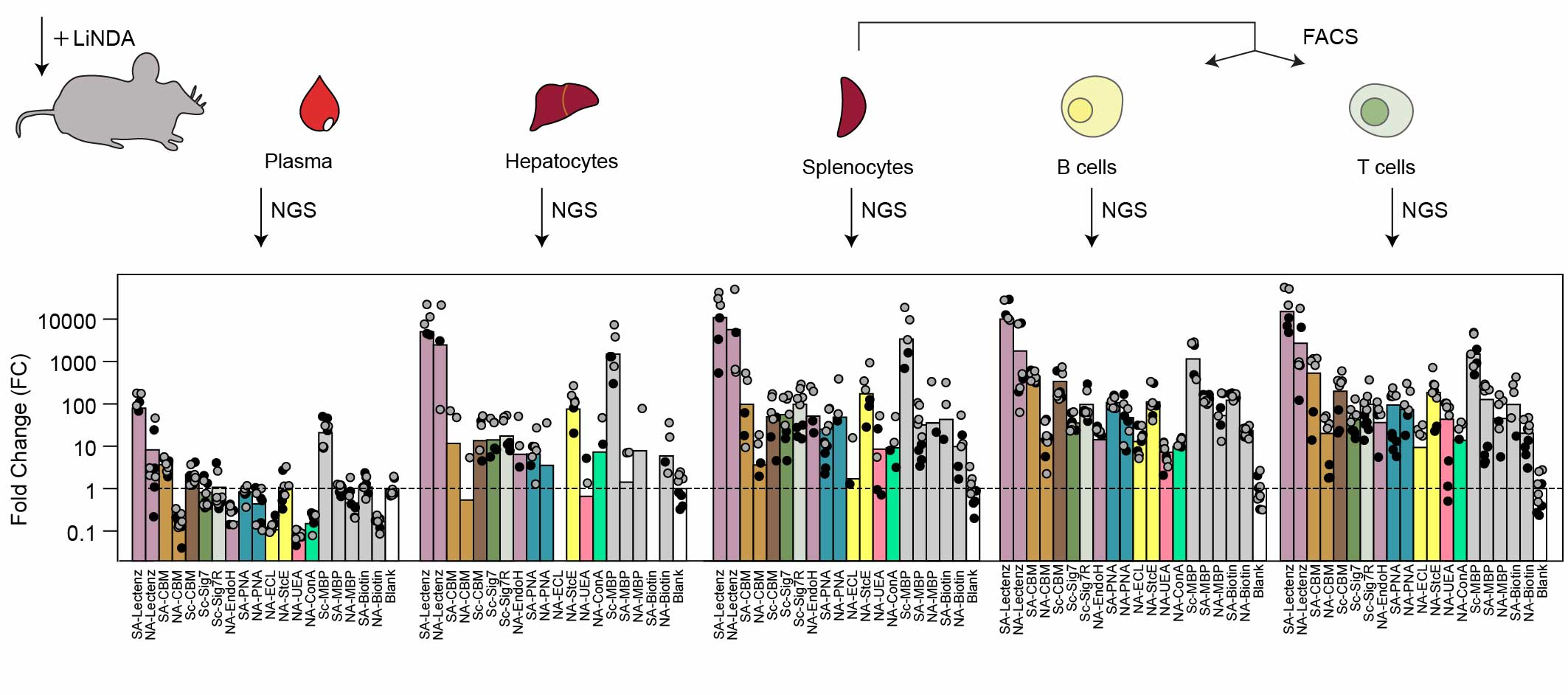

Fig. S12. *in vivo* binding profile of LiNDA. *in vivo* binding profile of LiNDA on plasma, hepatocytes, splenocytes, B-cells and T-cells. FC of φ-blank clones was set to one. Bar height represents the mean. Values represent mean of *n* = 2 (technical replicates) x 5 (DNA barcodes per construct).

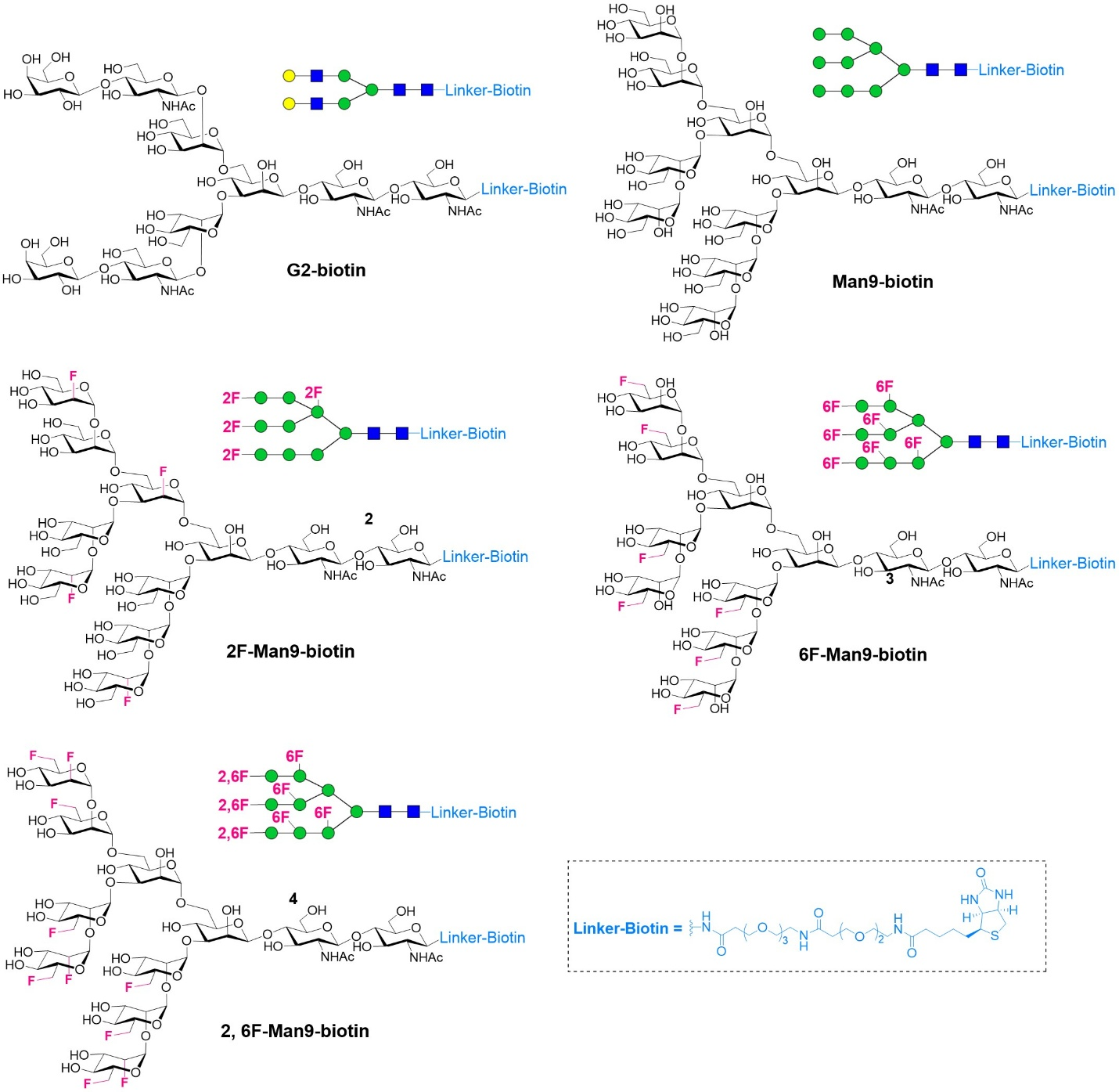

Fig. S13. Structures of the biotinylated glycans.

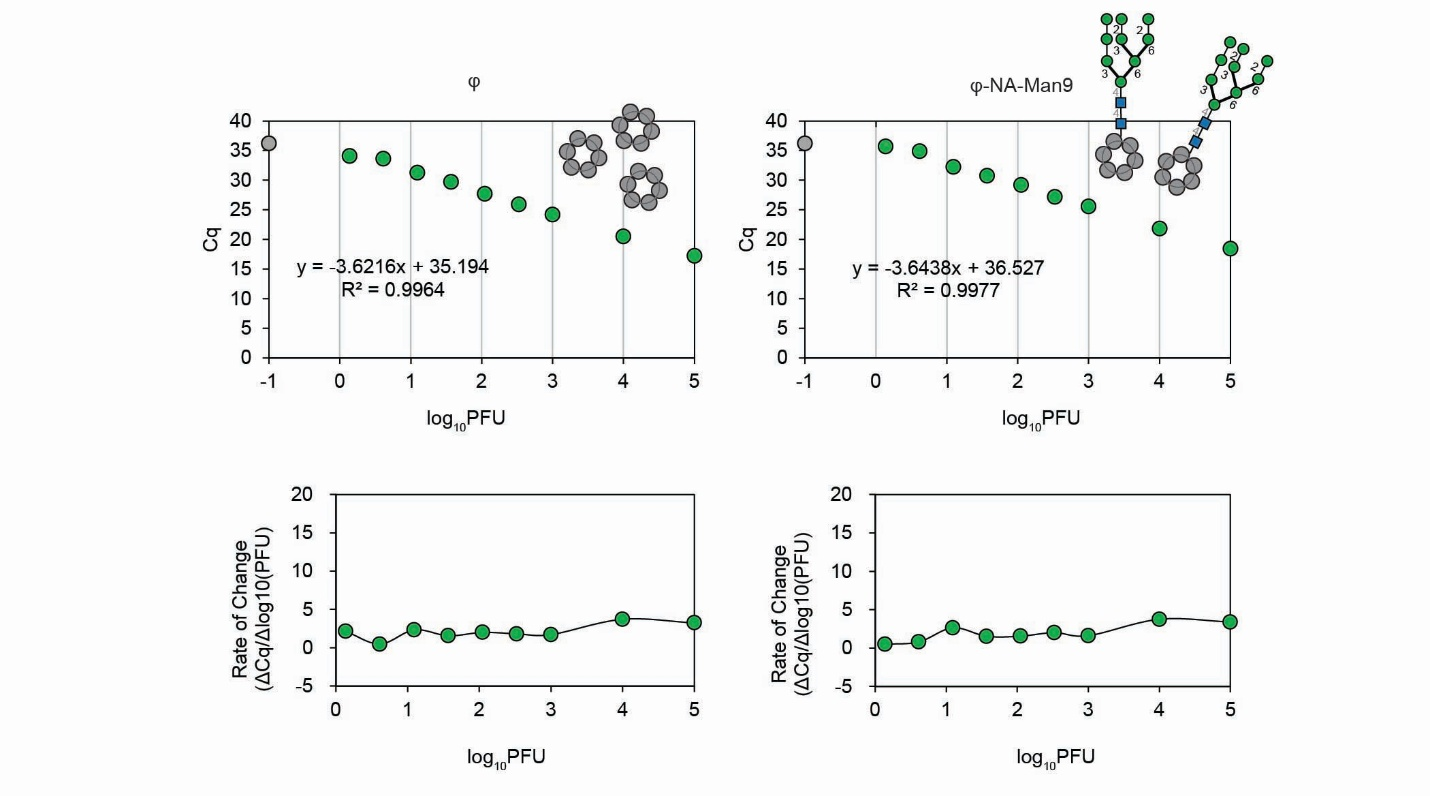

Fig. S14. Serial dilution of unmodified and Man9-containing phages. qPCR plots of unmodified (reproduced from fig. S2B) and Man9-containing phages shows no aggregation.

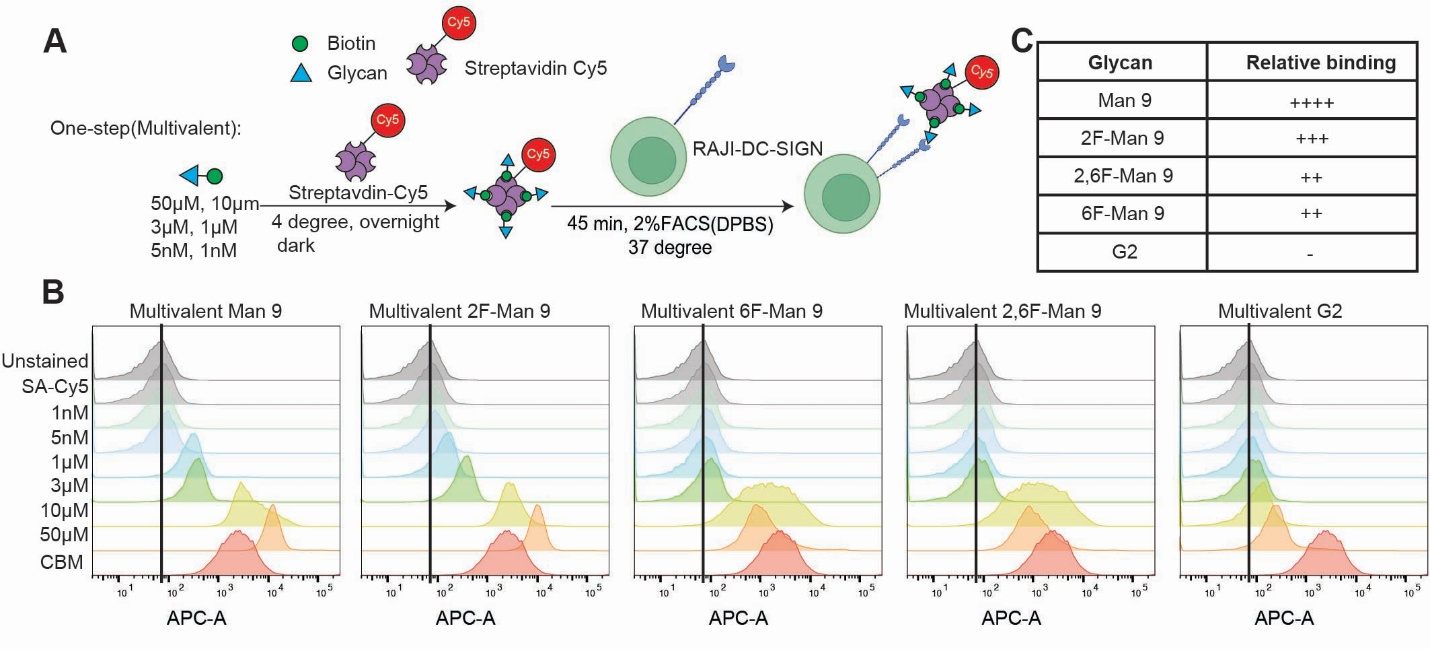

Fig. S15. Individual biotinylated glycans binding to Raji DC-SIGN cells measured by flow cytometry. (A) Scheme for conjugating multivalent display of Cy5-labelled biotinylated glycans (B) Histogram of binding profiles of individual biotinylated glycans as measured by flow (C) Relative binding hierarchy as normalized by MFI.

Table S1. Sequence of oligos used in this study.

| **Name** | **Sequence** |
| --- | --- |
| P1 | TTTTGGAGATTTTCAACGTG |
| P2 | CCCTCATAGTTAGCGTAACG |
| P3 | AGACGTGTGCTCTTCCGATC |
| P4 | AGGACCGGCCTTAAAGC |
| P5 | CAAGCAGAAGACGGCATACGAGATCGGTCTCGGCATTCCTGCTGAACCGCTCTTCCGATCTNNNNTTGGAGATTTTCAACGTG |
| P6 | AATGATACGGCGACCACCGAGATCTACACTCTTTCCCTACACGACGCTCTTCCGATCTNNNNACAGTTTCGGCCGA |

Table S2. List of LiNDA and LiGA mixtures used in this manuscript

To access the data concatenate URL as 48hd.cloud/file/20250512-1728LYooBO-DE

| **Library** | **Composition details** | **Naïve Composition** | **Experimental Data** | **Used in** |
| --- | --- | --- | --- | --- |
| LY.xlsx | SA-CBM  SA-MBP  SA-PNA  SA-Lectenz  SA-Biotin  Sc-CBM  Sc-MBP  Sc-Sig7  Sc-Sig7R  Blank | 20250512-1728LYooBO-DE  20250610-1728LYooBO-DE | 20250512-1728LYmbmYX-DE  20250512-1728LYmbaFWB-DE  20250512-1728LYmaaFWB-DE  20250512-1728LYikYX-DE  20250512-1728LYcoBLD-DE  20250512-1728LYbiYX-DE  20250610-1728LYmbmEYC-DE  20250610-1728LYmbaFWA-DE  20250610-1728LYmaaFWA-DE  20250610-1728LYikEYC-DE  20250610-1728LYcoBLD-DE  20250610-1728LYbiEYC-DE | Fig. 3B  Fig. 3C |
| LZ.xlsx | LY +  NA-CBM  NA-MBP  NA-PNA  NA-Lectenz  NA-ConA  NA-UEA  NA-ECL  NA-StcE  NA-PolySia  NA-Biotin | 20250716-1728LZooBO-GL | 20250716-1728LZuaaYX-GL  20250716-1728LZubaYX-GL  20250716-1728LZucaYX-GL  20250716-1728LZufaYX-GL | Fig. 2E  Fig. S11A  Fig. S12 |
| MOYA | LiGA MOX +  Man9-biotin  2F-Man9-biotin  6F-Man9-biotin  2,6F-Man9-biotin  G2-biotin  Man9-azido  Biotin  Glcb-C4-COOH-[MAX] | 20250903-87MOYAooBO-GL  20251007-87MOYAooNA-GL | 20250903-87MOYAzfaPXA-GL  20250903-87MOYAdctPXA-GL  20250903-87MOYAdcPXA-GL  20250903-87MOYAdcmPXA-GL  20250903-87MOYAcaPXA-GL  20250903-87MOYAbsPXA-GL  20251007-87MOYAehYX-GL  20251007-87MOYArjdYX-GL  20251007-87MOYArjdYX-GL | Fig. 4A  Fig. 4B |
| MOX | aMan-[840]; Mana-sp-[20]; Mana-sp-[50]; Mana-sp-[300]; Mana-sp-[500]; Mana-sp-[700]; Mana-C4-COOH-[25]; Mana-C4-COOH-[50]; Mana-C4-COOH-[150]; Mana-C4-COOH-[500]; Mana-PEG4-COOH-[25]; Mana-PEG4-COOH-[50]; Mana-PEG4-COOH-[150]; Mana-PEG4-COOH-[500]; L-Mana-C8-COOH-[25]; L-Mana-C8-COOH-[50]; L-Mana-C8-COOH-[150]; L-Mana-C8-COOH-[500]; L-Gala-C8-COOH-[20]; L-Gala-C8-COOH-[50]; L-Gala-C8-COOH-[150]; L-Gala-C8-COOH-[500]; L-Gala-C8-COOH-[Max]; L-Galb-C8-COOH-[20]; L-Galb-C8-COOH-[50]; L-Galb-C8-COOH-[150]; L-Galb-C8-COOH-[500]; L-Galb-C8-COOH-[Max]; Galb-C4-COOH-[20]; Galb-C4-COOH-[50]; Galb-C4-COOH-[150]; Galb-C4-COOH-[500]; Galb-C4-COOH-[Max]; Glcb-C4-COOH-[20]; Glcb-C4-COOH-[50]; Glcb-C4-COOH-[150]; Glcb-C4-COOH-[500]; L-Mana-C8-COOH-[MAX]; Mana-C4-COOH-[MAX]; L-dimannan-(a-COOH-[500]; (Man)3-[1730]; (Man)3-[1300]; (Man)3-[410]; Man4-C5-N3-[20]; Man4-C5-N3-[100]; Man4-C5-N3-[300]; Man4-C5-N3-[720]; Man4-C5-N3-[740]; Man4-P6-N3-[25]; Man4-P6-N3-[50]; Man4-P6-N3-[150]; Man4-P6-N3-[500]; Man4-P9-N3-[25]; Man4-P9-N3-[50]; Man4-P9-N3-[150]; Man4-P9-N3-[500]; Man4-P12-N3-[25]; Man4-P12-N3-[50]; Man4-P12-N3-[150]; Man4-P12-N3-[500]; L-Glca-C8-COOH-[500]; L-Glca-C8-COOH-[150]; L-Glca-C8-COOH-[50]; L-Glca-C8-COOH-[25]; L-Glcb-C8-COOH-[500]; L-Glcb-C8-COOH-[150]; L-Glcb-C8-COOH-[50]; L-Glcb-C8-COOH-[25]; L-Rhaa-sp-[500]; L-Rhaa-sp-[25]; L-Rhaa-sp-[50]; L-Rhaa-sp-[150]; Man-6-P-P3-[25]; Man-6-P-P3-[150]; Man-6-P-P3-[500]; Man-6-P-P3-[1000]; a-GalNAc-COOH-[135]; a-GalNAc-COOH-[540]; a-GalNAc-COOH-[1350]; b-GalNAc-Az-[10]; b-GalNAc-Az-[20]; b-GalNAc-Az-[50]; b-GalNAc-Az-[100]; b-GalNAc-Az-[500]; b-GalNAc-Az-[1000]; b-GalNAc-COOH-[10]; b-GalNAc-COOH-[20]; b-GalNAc-COOH-[50]; b-GalNAc-COOH-[135]; b-GalNAc-COOH-[540]; b-GalNAc-COOH-[1350]; Tri-GalNAc-COOH-[1000]; Tri-GalNAc-COOH-[500]; Tri-GalNAc-COOH-[100]; Di-N3-[970]; H type 6-[950]; H type 1-[700]; Tri-AN3-[1080]; LeA-[950]; Lex-[810]; B type 1-[620]; B type 2-[970]; B type 6-[920]; A type 1-[700]; A type 6-[590]; A type 2-[920]; Gala3Lex-[620]; 2'F-B type 2-[220]; 2'F-B type 2-[760]; H2-[430]; H3-[190]; Di-Lex-[410]; Ley-Lex-[350]; LeALex-[350]; Lex-LeA-[410]; Lec-LeX-[570]; Tri-Lex-[430]; Ley-Di-Lex-[510]; H-type-1-COOH-[135]; H-type-1-COOH-[1350]; H-type-2-COOH-[135]; H-type-2-COOH-[540]; H-type-2-COOH-[1350]; H-type-3-COOH-[100]; H-type-3-COOH-[500]; H-type-3-COOH-[1000]; H-type-4-COOH-[100]; H-type-4-COOH-[500]; H-type-4-COOH-[1000]; H-type-5-COOH-[100]; H-type-5-COOH-[500]; H-type-5-COOH-[1000]; H-type-6-COOH-[100]; H-type-6-COOH-[500]; H-type-6-COOH-[1000]; A-type-1-COOH-[135]; A-type-1-COOH-[1350]; A-type-1-COOH-[540]; A-type-2-COOH-[135]; A-type-2-COOH-[540]; A-type-2-COOH-[1350]; A-type-3-COOH-[135]; A-type-3-COOH-[540]; A-type-3-COOH-[1350]; A-type-4-COOH-[100]; A-type-4-COOH-[500]; A-type-4-COOH-[1000]; A-type-5-COOH-[135]; A-type-5-COOH-[540]; A-type-5-COOH-[1350]; A-type-6-COOH-[135]; A-type-6-COOH-[540]; A-type-6-COOH-[1350]; B-type-1-COOH-[135]; B-type-1-COOH-[540]; B-type-1-COOH-[1350]; B-type-2-COOH-[540]; B-type-3-COOH-[100]; B-type-3-COOH-[500]; B-type-3-COOH-[1000]; B-type-4-COOH-[1350]; B-type-4-COOH-[135]; B-type-4-COOH-[540]; B-type-5-COOH-[540]; B-type-5-COOH-[1350]; B-type-6-COOH-[135]; B-type-6-COOH-[540]; B-type-6-COOH-[1350]; GN-[590]; GN-[1050]; Lac-peg4-[1080]; Lac-[1030]; Lac-[1240]; LacNAc, LN-[970]; LacNAc, LN-[1110]; Lec-[680]; Galili-tri-[1000]; Pk-[860]; Gala3-type1-[350]; B2 tri-[350]; P1 tri-[620]; LacDiNAc-[50]; LNT-2-[430]; GNLN-[810]; 3'GN type1-[860]; LNnT-[240]; Globoside-P-[1030]; Globoside-P-[730]; P1 tetra-[970]; P1 penta-[620]; P1x penta-[620]; Tri-LN-[380]; 11-[50]; 11-[150]; 11-[500]; 11-[750]; 11-[780]; 6-[50]; 6-[150]; 6-[500]; 6-[750]; 6-[810]; 6-[1000]; 10-[50]; 10-[150]; 10-[500]; 10-[540]; 10-[750]; 10-[1000]; 9-[50]; 9-[160]; 9-[510]; 9-[730]; 9-[950]; 9-[970]; 8-[50]; 8-[140]; 8-[490]; 8-[760]; 8-[1000]; 7-[50]; 7-[140]; 7-[760]; 7-[970]; GM1-[460]; GM2-[190]; GM2-[460]; GM2-[590]; GM2-[1190]; CT\|Sda-[350]; GD1a-[110]; 3'S-Di-LeA-[160]; 3'SLeA-Lex-[570]; 3'S-Tri-LeX-[160]; 3'SLec-[430]; GM3-[190]; GM3-[540]; GM3-[1190]; 3'SLDN-[460]; 3'S-Di-Lec-[270]; 3'SLecLN-[860]; 3'SLN-Lec-[410]; 3'S-Di-LN-[1350]; 3'STri-LN-[160]; 3'SLec (Gc)-[350]; 3'SL (Gc)-[490]; 3'SLN (Gc)-[570]; 3'-KDNLec-[760]; 3'KDNLN-[510]; 6'SL-[620]; 6'SL-[760]; 6'SLN-[350]; 6'SLN (Gc)-[430]; 6'SLDN-[620]; 6'SLN-Lec-[300]; 6'S-Di-LN-[300]; GD2-[460]; GD3-[320]; GT2-[160]; GT3-[510]; GQ2-[140]; (Galf)4-[<8]; AzOH; blank | 20250716-87MOXooPAN-LH | 20250716-87MOXbcbmVOB-LH  20250716-87MOXbcVOB-LH  20250716-87MOXbeclVOB-LH  20250716-87MOXbsVOB-LH  20250716-87MOXioaVOB-LH  20250716-87MOXlbaVOB-LH  20250716-87MOXmqaVOB-LH  20250716-87MOXpbaVOB-LH  20250716-87MOXpsbVOB-LH  20250716-87MOXqgVOB-LH | Fig. S7  Fig. S8  Fig. S9 |
